# Metabolic auxotrophies induce aggregation to facilitate nutrient acquisition from neighbouring cells

**DOI:** 10.64898/2026.12.12.772204

**Authors:** Benedikt Pauli, Juliana F. Averdiek, Susana Pereira, Saskia Schuback, Rainer Kurre, Leonardo Oña, Hanna Isaksson, Mitja Remus-Emsermann, Stefan Walter, Jörg Deiwick, Ákos T. Kovács, Christian Kost

**Author notes:** **Email addresses of the corresponding authors:** and.

## Abstract

Metabolic auxotrophies are common in natural microbial communities. As auxotrophic bacteria cannot produce certain growth-essential metabolites, it remains unclear how they remain viable. While environmental pools and other microbes represent potential sources of the required metabolites, fluctuating environmental conditions and community compositions jeopardize a sustainable supply. Here we aim to uncover survival strategies of auxotrophs by combining coculture experiments between prototrophic and amino acid auxotrophic strains of five bacterial species with microscopic imaging, chemical, and proteomic analyses. Our results show that auxotrophs convergently aggregate with prototrophs, utilizing released amino acids or killing interaction partners to obtain metabolites. Consistently finding an activation of the stringent response in auxotrophs suggests starvation likely triggers the observed aggregative behaviours. These results demonstrate that auxotrophs commonly use cell-cell aggregation as a survival strategy, thus indicating that metabolic dependencies drive the emergence of intercellular metabolic cross-feeding interactions that shape the spatial organisation within natural microbial communities.

## Introduction

Bacteria predominantly exist in taxonomically and metabolically diverse communities ^1,2^. Within these assemblages, strains and species interact in multifarious ways, thus giving rise to complex interaction networks. These dynamic networks are generally believed to shape community-level functions that are essential for ecosystems, hosts, and biogeochemical cycles^3–5^. Understanding the factors that determine the establishment and maintenance of ecological interactions is therefore critical to designing and manipulating microbial consortia in desired ways.

A striking feature commonly characterizing natural microbial communities is the prevalence of strains that have lost the biosynthetic capacity to autonomously synthesize essential metabolites such as amino acids, nucleobases, or vitamins^6,7^. Previous work has established why these so-called auxotrophic strains evolve: taking up the required metabolites from the local environment can provide auxotrophs with a growth advantage relative to prototrophic strains that produce the corresponding metabolites^8,9^. Consequently, newly evolved auxotrophic mutants increase in frequency and persist within populations as long as required metabolites are sufficiently available. However, where do the metabolites come from auxotrophic bacteria essentially require to grow? In principle, two main sources are conceivable. First, lysed cells and other necro biomass liberate a range of suitable metabolites^10,11^. Second, bacteria regularly release considerable amounts of metabolites, for example as a consequence of overflow metabolism^12–14^. Both mechanisms can increase the environmental availability of metabolites, potentially explaining the evolution and persistence of auxotrophic mutants.

However, natural environments such as soil, water, or animal guts are highly dynamic and subject to continuous change. For example, locally available nutrient pools deplete and the species composition of microbial communities can shift in response to changing environmental conditions or ecological disturbances. Consequently, the cellular neighbourhood of auxotrophic strains can change in ways that essential metabolites are no longer available in sufficient amounts^15–17^. The transient and dynamic nature of environmental conditions therefore challenges the long-term persistence of auxotrophic bacteria, which is especially pronounced in aqueous environments, where rates of metabolite diffusion and turnover of potential interaction partners are particularly high. A solution to this problem is cell-cell adhesion^16,18,19^. By physically attaching to metabolically complementary bacterial cells, auxotrophic genotypes solve two problems at once. First, being in close proximity to metabolite-producing donors minimizes a diffusion-based loss of the exchanged metabolite into the extracellular environment. Second, as long as the donor remains metabolically active, cell-cell attachment promotes a reliable and continuous supply of the metabolites auxotrophs essentially require to grow. Bacteria commonly aggregate in free-floating clusters or surface-attached biofilms^20,21^ that are well-known to affect metabolic interactions. However, it remains generally unclear whether and to which extent starvation for essential nutrients, as for example experienced by amino acid auxotrophic bacteria, modifies cellular traits in ways that facilitate cell-cell aggregation to enable such metabolic interactions. If this is the case, amino acid starvation would link metabolic dependencies to the emergence of spatial structures in microbial communities.

To test the hypothesis that auxotrophic bacteria commonly aggregate to facilitate a diffusion-based nutrient acquisition from prototrophic strains, we systematically analysed pairwise cocultures between auxotrophic and prototrophic genotypes, including five bacterial species and two different amino acid auxotrophies. This approach allowed us to determine whether and to which extent the observed responses depend on the bacterial species and type of metabolic auxotrophy considered. Furthermore, combining growth measurements with fluorescence microscopy, chemical, and proteomic analyses allowed us to evaluate the main hypothesis and identify the underlying molecular mechanisms. Specifically, we addressed the following three main questions: (1) Does amino acid starvation trigger cell-cell aggregation in auxotrophic bacteria to facilitate metabolic interactions? (2) Is the stringent response, a well-known indicator for amino acid starvation, activated in amino acid-deprived auxotrophs? (3) Which regulatory and structural proteins are differentially regulated in auxotrophs upon amino acid starvation?

## Results

### Prototrophic strains support the growth of cocultured auxotrophs

We first investigated whether prototrophic strains could sustain the growth of cocultured auxotrophs. To this end, we focused on five bacterial species: *Acinetobacter baylyi*, *Bacillus subtilis*, *Escherichia coli*, *Pseudomonas fluorescens*, and *Shewanella oneidensis* (Supplementary Table 1). For each species, we used prototrophic strains as well as one or two engineered auxotrophic genotypes that are unable to produce one of the two amino acids histidine and tryptophan. By selecting this phylogenetically broad set of laboratory strains, which do not share a coevolutionary history, we ensured that the observed responses are independent of an evolutionary adaptation to specific interaction partners. In principle, two separate factors can independently affect the growth of auxotrophic recipients. First, the capacity of the prototrophic donor to provide metabolites (Fig. 1a), and, second, the ability of auxotrophic mutants to acquire them (Fig. 1b). Hence, to test if prototrophs can support the growth of cocultured auxotrophs, we quantified the growth of auxotrophs, when grown in pairwise coculture with a prototrophic strain relative to its growth under monoculture conditions without amino acid supplementation. As a control, auxotrophs were additionally cultivated in the presence of replete concentrations of both focal amino acids (i.e. histidine and tryptophan, 150 µM each) to determine the growth they maximally achieve when amino acids are abundantly available^8,22^.

**Figure 1.**
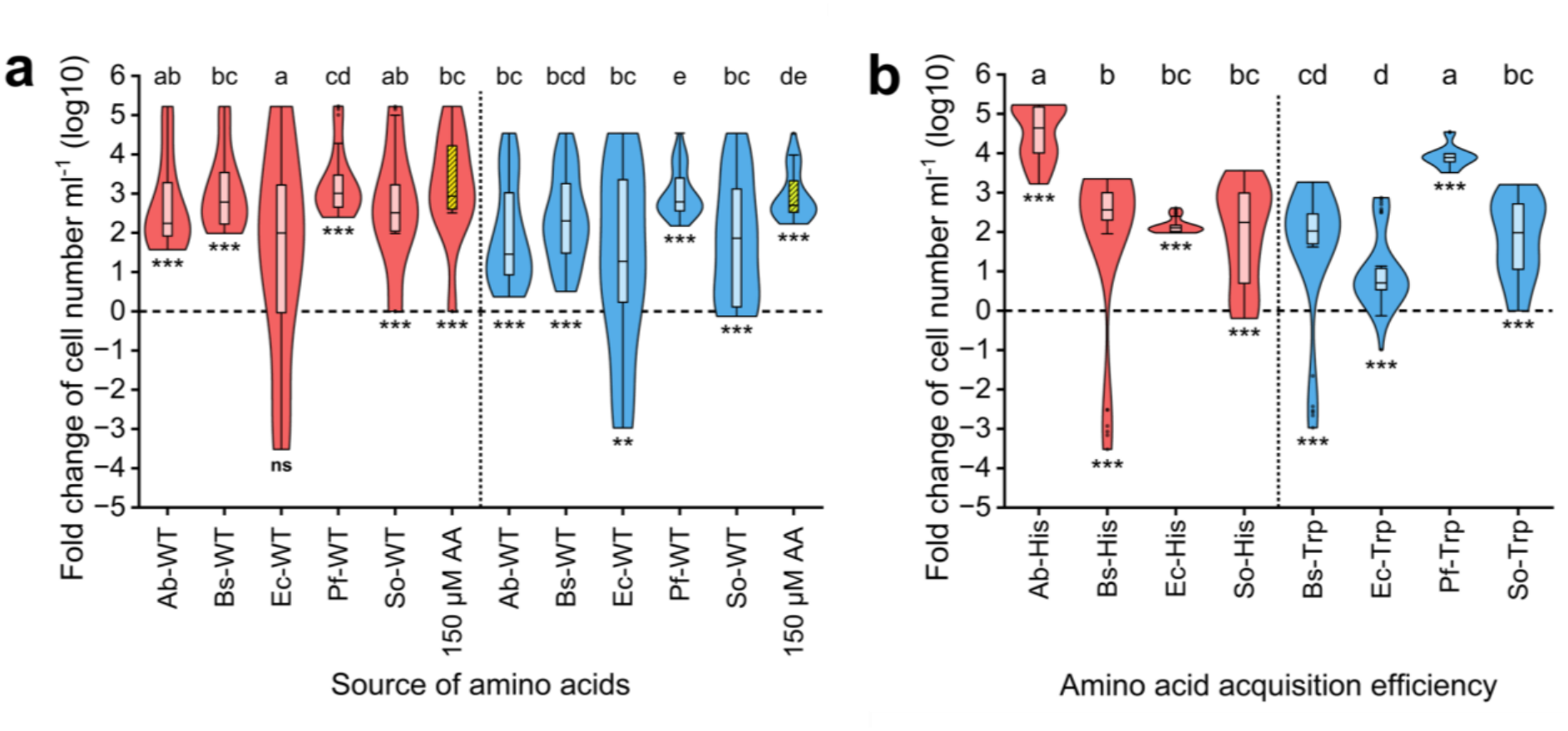
Prototrophic bacteria commonly support the growth of auxotrophic strains. Effect of prototrophic donor strains (WT) and amino acid supplementation (150 µM each, histidine and tryptophan) on the growth of auxotrophic bacteria unable to produce either histidine (His, red) or tryptophan (Trp, blue), relative to their growth in monoculture without amino acid supplementation (i.e. dashed line at zero), expressed as fold change in cell number. Auxotrophic and prototrophic strains of five species were cocultured in all possible pairwise combinations (n = 8) (see Supplementary Table 1 for abbreviations). Shown is the cumulative growth of **a** all auxotrophic strains in pairwise coculture with individual prototrophic wild type strains (light box plots) and in monocultures supplemented with both amino acids (yellow hatched box plots) and **b** individual auxotrophic strains in pairwise coculture with all individual prototrophic wild type strains. Box plots indicate the median (horizontal line), interquartile range (IQR; boxes, 25–75 percentile), and 1.5x IQR whiskers. Violin plots visualize the data distribution based on kernel density estimation using the Silverman bandwidth without extension, scaled to the maximum of each distribution. Asterisks below box-violin plots indicate significant growth advantages from coculturing with prototrophs (one-sample Wilcoxon Signed-Rank test against zero followed by Benjamini-Hochberg correction: ns P > 0.05; **P < 0.01; ***P < 0.001; n = 32-40). Different letters above box-violin plots indicate significant differences between groups (Kruskal-Wallis test followed by Benjamini-Hochberg correction: P < 0.05; n = 32-40). Exact P-values are reported in Supplementary Table 2 and Supplementary Table 3. Source data are provided as a Source Data file.

The results of this coculture experiment revealed that the vast majority of the tested prototrophic strains was capable of supporting the growth of auxotrophic genotypes in coculture (one sample Wilcoxon Signed-Rank test with Benjamini-Hochberg correction: P < 0.05, Fig. 1a, Supplementary Table 2). The only exception to this pattern were histidine auxotrophs grown in coculture with the *E. coli* prototrophic strain (one sample Wilcoxon Signed-Rank test with Benjamini-Hochberg correction: P = 0.53, Fig. 1a, Supplementary Table 2). Strikingly, comparing the realized growth support auxotrophs received in coculture with prototrophic genotypes to the growth they could maximally achieve when amino acids were supplemented in excess revealed that the growth levels observed under both conditions were quantitatively comparable in most cases (Kruskal-Wallis test with Benjamini-Hochberg correction: P < 0.05, Fig. 1a, Supplementary Table 3). However, neither the degree to which prototrophic strains supported the growth of cocultured auxotrophs (Kruskal-Wallis test with Benjamini-Hochberg correction: P < 0.05, Fig. 1a, Supplementary Table 3), nor the extent to which auxotrophs benefitted from the presence of cocultured prototrophs (Kruskal-Wallis test with Benjamini-Hochberg correction: P < 0.05, Fig. 1b, Supplementary Table 3) showed consistent, species-specific differences. Nevertheless, individual auxotrophs such as the histidine auxotrophic genotype of *A. baylyi* or the tryptophan auxotrophic genotype of *P. fluorescens* displayed an enhanced ability to acquire nutrients from cocultured prototrophs (Kruskal-Wallis test with Benjamini-Hochberg correction: P < 0.05, Fig. 1b, Supplementary Table 3). Furthermore, comparing the different auxotrophy-causing mutations across species revealed that, on average, histidine auxotrophs benefitted significantly more from the presence of cocultured prototrophs than the tryptophan auxotrophic mutants (linear mixed-effects model: P = 8.323 × 10^-5^, F = 15.899, n = 160, Supplementary Fig. 1). Together, these results corroborate that prototrophic strains enabled the growth of cocultured auxotrophs, indicating the rapid establishment of metabolic interactions between both genotypes.

### Externalized amino acids cannot explain the growth of cocultured auxotrophs

Next, we asked whether the growth support auxotrophic genotypes received in coculture was due to amino acids prototrophic strains released into the extracellular environment. To verify this, we quantified the amount and spectrum of amino acids prototrophic strains had released into the extracellular space until their mid-exponential growth phase using liquid chromatography-tandem mass spectrometry (LC-MS/MS). Strikingly, the concentration of the two focal amino acids (i.e. histidine and tryptophan) that was present in the cell-free culture supernatant was below the medium-specific detection limit (Supplementary Table 4). The same pattern was observed for most of the remaining amino acids (Supplementary Table 4), indicating that an diffusion-based exchange of amino acids via the extracellular environment among free-living planktonic cells could not account for the growth observed in cocultured auxotrophs. Instead, we hypothesized that a continuous release and uptake of metabolites among physically aggregated cells could potentially explain the growth auxotrophic genotypes showed in coculture.

### Auxotrophs seek spatial proximity to amino acid donors

To address whether auxotrophic bacteria adhere to prototrophic strains to facilitate an exchange of essential amino acids between both cells, we developed a new technique to quantify the propensity with which bacterial strains aggregated with other cells of the same or a different genotype in shaken liquid environments. The main problem in this case is that during the preparation of slides for microscopic imaging, cells might be brought into closer contact without having directly interacted in the liquid culture before. Conversely, cells might interact with each other in the shaken medium, yet not localize in immediate proximity when settled on a microscope slide. Solving this issue requires the establishment of a theoretical baseline of physical proximity to which experimentally observed cell-cell distances can be compared to. To achieve this, we first labelled all of focal bacterial strains using different fluorescent reporters to distinguish strains in cocultures. Next, we cultivated populations in mono- or cocultures in shaken, liquid environments and then fixed cells, thus preserving the spatial organisation of potential cellular aggregates. The three-dimensional structure of individual cells relative to one another and within potential cellular aggregates was captured by acquiring fluorescence images. This allowed us to extract the nearest-neighbour distance distribution for each of the focal strains. The resulting experimentally-observed distributions were then compared to theoretical distributions, which were generated using Monte Carlo simulations. These were based on the specific biological parameters of the sample (e.g. cell number), but otherwise assumed a random spatial distribution. From these computational analyses resulted a single value, describing how consistently the focal strains exhibits aggregative behaviour in a specific sample. Comparing the resulting *clustering likelihood values* of auxotrophic or prototrophic strains across different supplementation regimes provides a qualitative measure of the spatial assortment (hereafter: *clustering propensity*) exhibited in response to nutrient starvation. Clustering propensities for two distinct aggregative behaviours are derived: (i) *self-clustering*, which refers to spatial associations between homotypic cells (e.g. auxotrophs clustering with themselves) and (ii) *partner-clustering*, which denotes aggregation among genetically different cells, including intraspecific associations between auxotrophs and prototrophs (see Methods for details). Together, this metric describes the likelihood that cells in shaken liquid environments form aggregates rather than existing in a planktonic state. The spatial proximity between cells within cellular aggregates likely represents a key factor driving the exchange of metabolites between cells in shaken liquid environments.

The conducted experiments focused on the histidine and tryptophan auxotrophs of the Gram-negative bacterium *Escherichia coli* and the Gram-positive bacterium *Bacillus subtilis* that were cocultured individually with the prototrophic variants of the five focal species. Additionally, each of these auxotrophic and prototrophic strains was cultivated in isolation to determine their tendency to aggregate independent of any influence or cue from other co-occurring bacterial genotypes. Consequently, cultivating both mono- and cocultures in deprivation and abundance of both focal amino acids (i.e. histidine and tryptophan) and comparing their tendency to aggregate under both conditions allowed us to determine whether and to what extent starvation for the required amino acids caused cell-cell aggregation in auxotrophs.

Examining monocultures first, we observed that the different prototrophic strains exhibited a species-specific response to the two amino acid supplementation regimes (Fig. 2). Specifically, prototrophic *B. subtilis* and *S. oneidensis* displayed an increased tendency to aggregate in the absence of amino acids relative to supplemented conditions, whereas *A. baylyi* and *P. fluorescens* showed the opposite pattern and *E. coli* remained unresponsive (independent samples Mann-Whitney U test: P < 0.05, Fig. 2, Supplementary Table 5). In contrast, when monocultures of auxotrophs were analysed in the same way, three of the four genotypes tested revealed a significantly increased propensity to aggregate when amino acid availability was low relative to fully supplemented conditions (independent samples Mann-Whitney U test: P < 0.05, Fig. 2, Supplementary Table 5). The observation that auxotrophic strains increased their aggregative behaviour even in the absence of another genotype indicates that amino acid starvation itself triggers the adhesiveness of auxotrophic cells, rather than being a response induced by the presence of other bacterial genotypes. Notably, monocultures of *Bacillus* auxotrophic for tryptophan consistently contained large numbers of swollen and ruptured cells under nutrient-limiting conditions, potentially indicating active or passive cell lysis (Supplementary Fig. 2).

**Figure 2.**
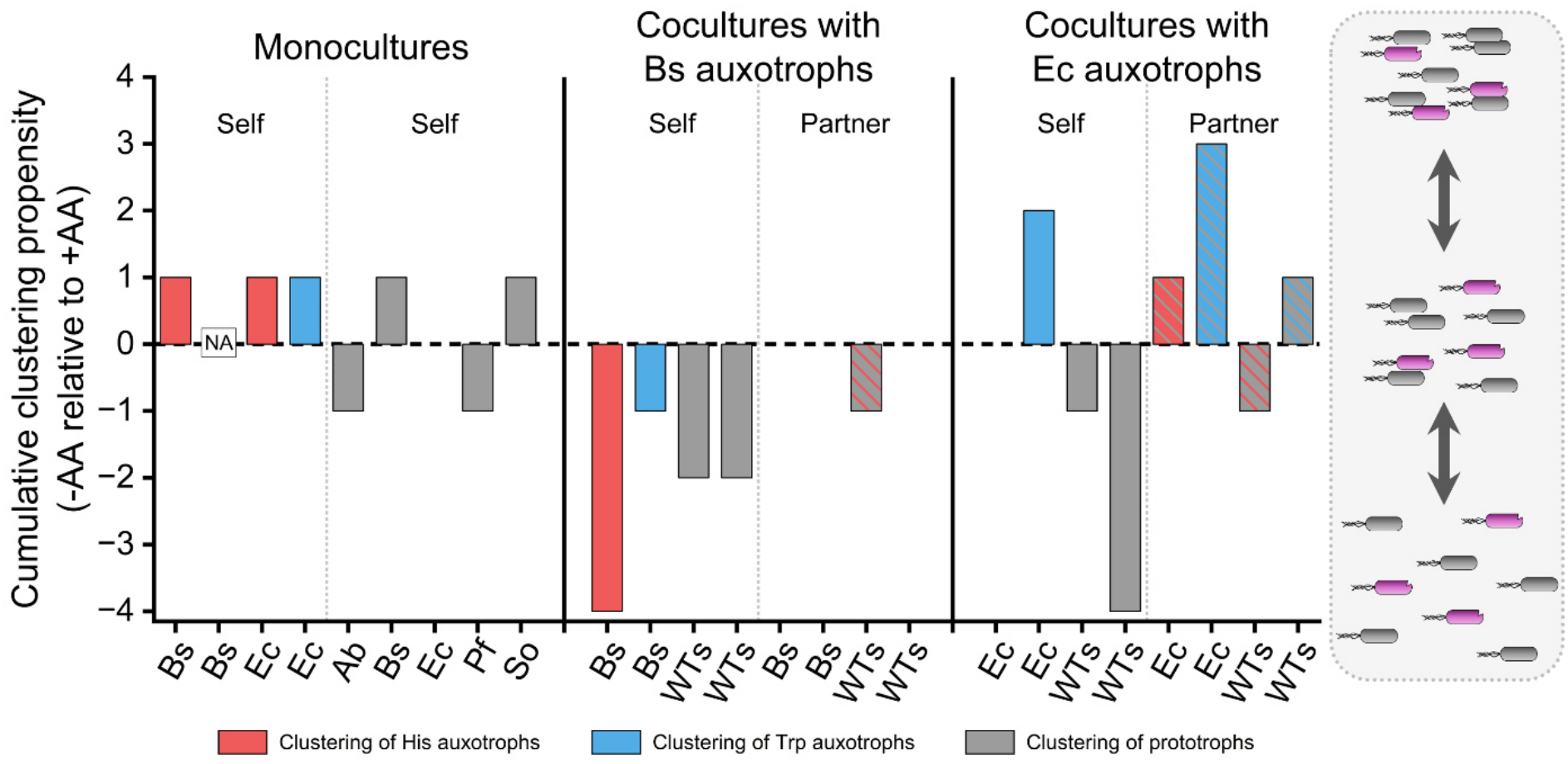
Amino acid deprivation triggers aggregation in auxotrophic bacteria. Shown is the aggregative behaviour of individual prototrophic and auxotrophic strains (see Supplementary Table 1 for abbreviations) in monoculture (left, possible range:-1 to +1), as well as the cumulative results of auxotrophic strains of *B. subtilis* (Bs, centre) and *E. coli* (Ec, right) in pairwise cocultures (possible range:-5 to +5) with prototrophic wild type strains of all five species (WTs). Clustering propensity reflects an overall increase (>0) or decrease (<0) in cell proximity (see schematic to the right) under amino acid deprivation (-AA) relative to amino acid replete conditions (+AA). The respective bars depict pooled cases of auxotrophic or prototrophic strains displaying significantly in- or decreased as well as non-significantly altered tendencies for clustering, as determined by comparing the clustering likelihood values from the two test conditions (i.e.-AA and +AA) using a two-sided Mann-Whitney U test (P < 0.05; n = 14-60). The corresponding clustering likelihood values were derived from statistical comparisons of the experimentally observed nearest-neighbour distance distributions to Monte Carlo simulation-based distributions. Filled bars correspond to homotypic self-clustering, while striped bars represent heterotypic partner-clustering with stripe colour indicating the clustering partners. The dashed zero-line corresponds to non-significant changes. Grey and purple cells in the schematic symbolize prototrophic and auxotrophic strains, respectively, that indicate different levels of clustering (arrows). Cutouts in the upper right corner of the cell outlines of auxotrophs are a stylised representation of their metabolic auxotrophy. Source data are provided as a Source Data file and individual P-values are reported in Supplementary Table 5.

In contrast to the observations made under monoculture conditions, *B. subtilis* auxotrophic strains showed a reduced tendency for self-clustering when cocultured with prototrophic strains without amino acid supplementation (independent samples Mann-Whitney U test: P < 0.05, Fig. 2, Supplementary Table 5). While these auxotrophs did not show an increased level of partner-clustering (independent samples Mann-Whitney U test: P < 0.05, Fig. 2, Supplementary Table 5), the decreased level of self-clustering in comparison to monocultures suggests they may still have actively sought spatial proximity to potential donor strains to maximize the access to the required nutrients, potentially by inducing cell lysis in interaction partners (Supplementary Fig. 2b).

Regarding unsupplemented cocultures involving *E. coli* auxotrophs, we observed that cocultured prototrophic strains showed reduced homotypic aggregation, whereas auxotrophic strains within these cocultures either remained undecisive or even increased self-clustering, which is in line with the results of the corresponding monocultures. Importantly, auxotrophs also exhibited an increased tendency to aggregate with cocultured prototrophs (i.e. partner-clustering), which is consistent with the intensified clustering behaviour previously observed in monocultures of *E. coli* (independent samples Mann-Whitney U test: P < 0.05, Fig. 2, Supplementary Table 5). Together, these behavioural changes of metabolically dependent *E. coli* auxotrophs under nutrient deprivation point towards an increased tendency to aggregate unspecifically with other cells, independent of their metabolic phenotype.

In summary, amino acid deprivation generally induced cell-cell aggregation in auxotrophic, but not in prototrophic strains (independent samples Mann-Whitney U test: P < 0.05, Fig. 2, Supplementary Table 5). These observations raise the question which molecular mechanisms drove the observed behavioural changes.

### Amino acid starvation activates the stringent response in auxotrophic strains

Given that auxotrophic genotypes of both *E. coli* and *B. subtilis* changed their aggregative behaviour upon amino acid deprivation, we sought to understand the molecular pathways that might be involved in regulating the observed changes. A likely candidate is the stringent response, a well-known, stress-induced regulatory pathway in bacteria^23,24^. Specifically, when bacteria experience nutrient deprivation, such as a shortage of amino acids, the stringent response is activated. Regulatory changes that are triggered upon induction of the stringent response result, for example, in a rerouting of metabolic fluxes as well as shifts in the synthesis of substances involved in the formation of biofilms, such as exopolysaccharides^25–27^. Hence, to examine a possible involvement of the stringent response in triggering the observed upregulation of cellular adhesiveness upon amino acid deprivation, we quantified the amount of the alarmone (p)ppGpp, the central signalling molecule of the stringent response pathway. For this, we cultivated both prototrophic and auxotrophic strains in monocultures supplemented with low or high concentrations of both amino acids (i.e. histidine and tryptophan) and subsequently analysed the cell extracts using LC-MS/MS analysis (see Methods for details).

LC-MS/MS analysis indeed confirmed that auxotrophs experiencing nutrient deprivation exhibited elevated (p)ppGpp levels, while supplementation with the required amino acids significantly reduced the levels of this stress-signalling molecule in auxotrophic cells (Kruskal-Wallis test with Benjamini-Hochberg correction: P < 0.05, Fig. 3, Supplementary Table 6). In contrast, prototrophic strains were generally characterized by low (p)ppGpp levels, independent of amino acid supplementation (Kruskal-Wallis test with Benjamini-Hochberg correction: P < 0.05, Fig. 3, Supplementary Table 6). Further, strain-wise comparisons revealed that in some of the prototrophic strains tested (i.e. *E. coli* and *B. subtilis*), amino acid supplementation reduced (p)ppGpp levels (independent samples Mann-Whitney U test and Kruskal-Wallis test with Benjamini-Hochberg correction: P < 0.05, Supplementary Fig. 3, Supplementary Table 7), while in the other three species tested, (p)ppGpp levels remained unchanged (Kruskal-Wallis test with Benjamini-Hochberg correction: P > 0.05, Supplementary Fig. 3, Supplementary Table 7). These findings point to species-specific differences in the utilization of environmentally available metabolites. Together, the results confirm that amino acid deprivation is a key factor triggering the stringent response in auxotrophic bacteria, prompting us to investigate how these regulatory changes affect the proteome of auxotrophic and prototrophic genotypes.

**Figure 3.**
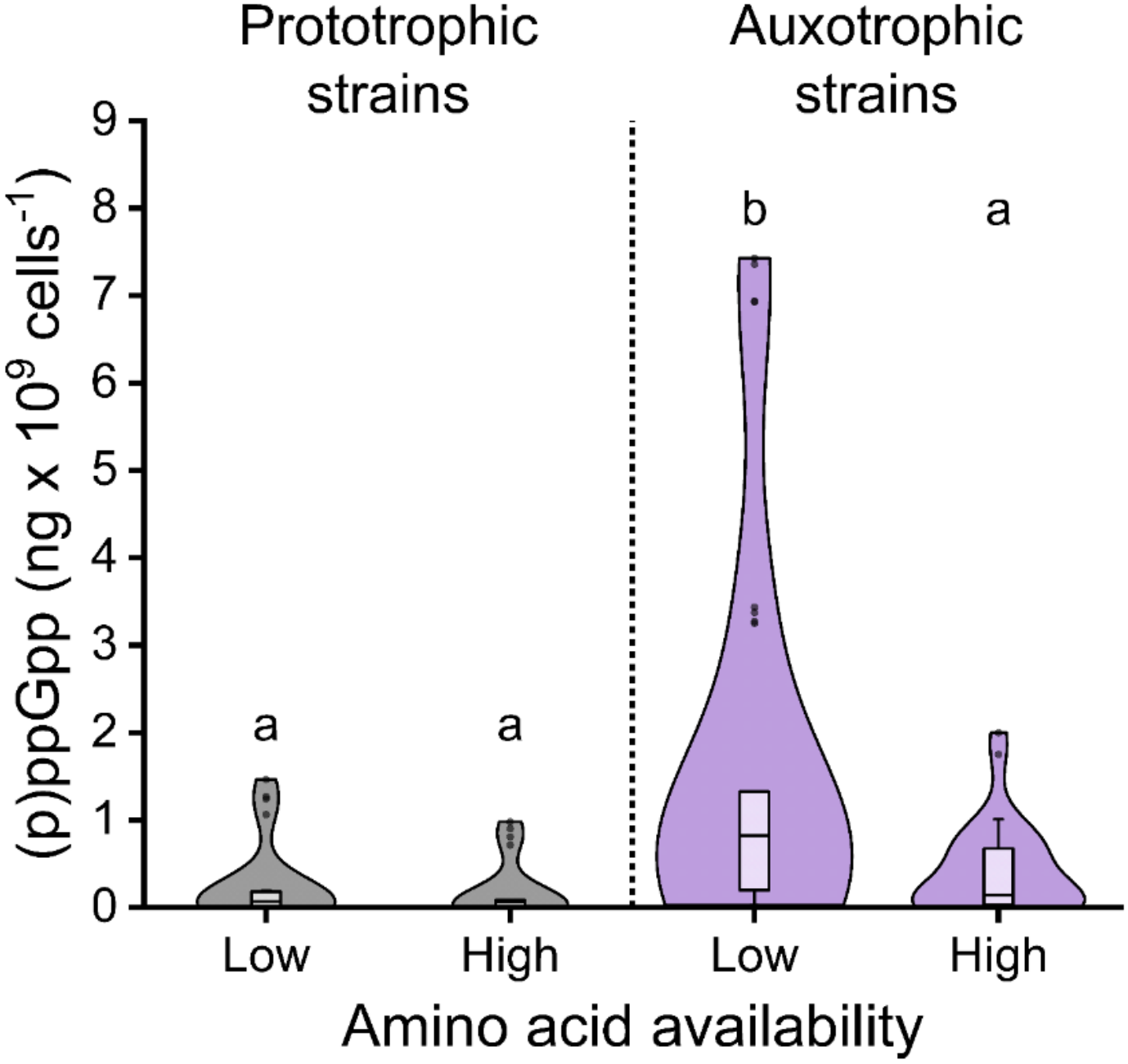
Amino acid deprivation induces (p)ppGpp synthesis in auxotrophic strains. Shown are (p)ppGpp concentrations of all prototrophic (grey violins) and auxotrophic strains (purple violins) under monoculture conditions (see Supplementary Table 1). Cultures were either supplemented with low (2-100 µM of both histidine and tryptophan) or high amounts of amino acids (150 µM of both histidine and tryptophan). Populations were probed in their mid-exponential growth phase and (p)ppGpp concentrations were determined by LC-MS/MS analysis. For a description of box-violin plots see Fig. 1. Different letters above violins indicate significant differences between groups (Kruskal-Wallis test followed by Benjamini-Hochberg correction: P < 0.05; n = 20-34). Exact P-values are reported in Supplementary Table 6.

### Auxotrophs remodel their proteome to derive metabolites from donor strains

To unravel the molecular mechanisms underlying the behavioural changes auxotrophic cells displayed upon nutrient deprivation, we quantitatively analysed the proteomes of auxotrophic and prototrophic genotypes of the three species *A. baylyi*, *B. subtilis*, and *E. coli*. For this, the three species and respective genotypes were cultivated in isolation under high or low amino acid supplementation and their proteomes were extracted in their mid-exponential growth phase. We focused our analysis on two key comparisons. First, we examined the abundance of individual proteins in auxotrophs cultivated under low versus high amino acid supplementation. Second, we determined differences in protein levels between auxotrophic and prototrophic strains under low levels of amino acid supplementation. Together, these comparisons allowed us to identify proteomic changes that are caused by amino acid starvation *per se*, as well as to capture those that result from the metabolic auxotrophy. We focussed our attention on functional protein clusters that showed a strong level of differential regulation as well as proteins that are known to be implicated in cell-cell adhesion, biofilm formation, or starvation-related responses (see Methods for details).

In the *A. baylyi* auxotroph, we first observed reduced protein level of a type VI secretion system, indicating that these cells potentially lowered their level of antagonistic behaviours (Fig. 4a, Source data 1). Second, we found an increased abundance of proteins involved in the biosynthesis of membrane-bound (lipo-) polysaccharides alongside enhanced type IV pilus assembly (Fig. 4a, Source data 1), pointing to an increased potential for aggregation. Third, the fatty acid metabolism exhibited alterations, with a specific shift from saturated to unsaturated fatty acids (Fig. 4a, Source data 1), a change known to increase membrane fluidity^28^, potentially facilitating nutrient acquisition from external sources. Lastly, we detected a general regulatory shift in metabolism, including changes in tRNA modification and vitamin biosynthesis, as well as alterations attributable to the removal of the *hisD* gene (Fig. 4a, Source data 1). These changes may reflect a general strategy to conserve energy and redirect resources towards sustaining the aforementioned proteomic alterations. Together, the observed proteomic shifts suggest that the *Acinetobacter* strain, auxotrophic for histidine, downregulates proteins involved in antagonistic interactions, while upregulating proteins involved in aggregative behaviour, aligning with the need to acquire amino acids from other bacterial cells.

**Figure 4.**
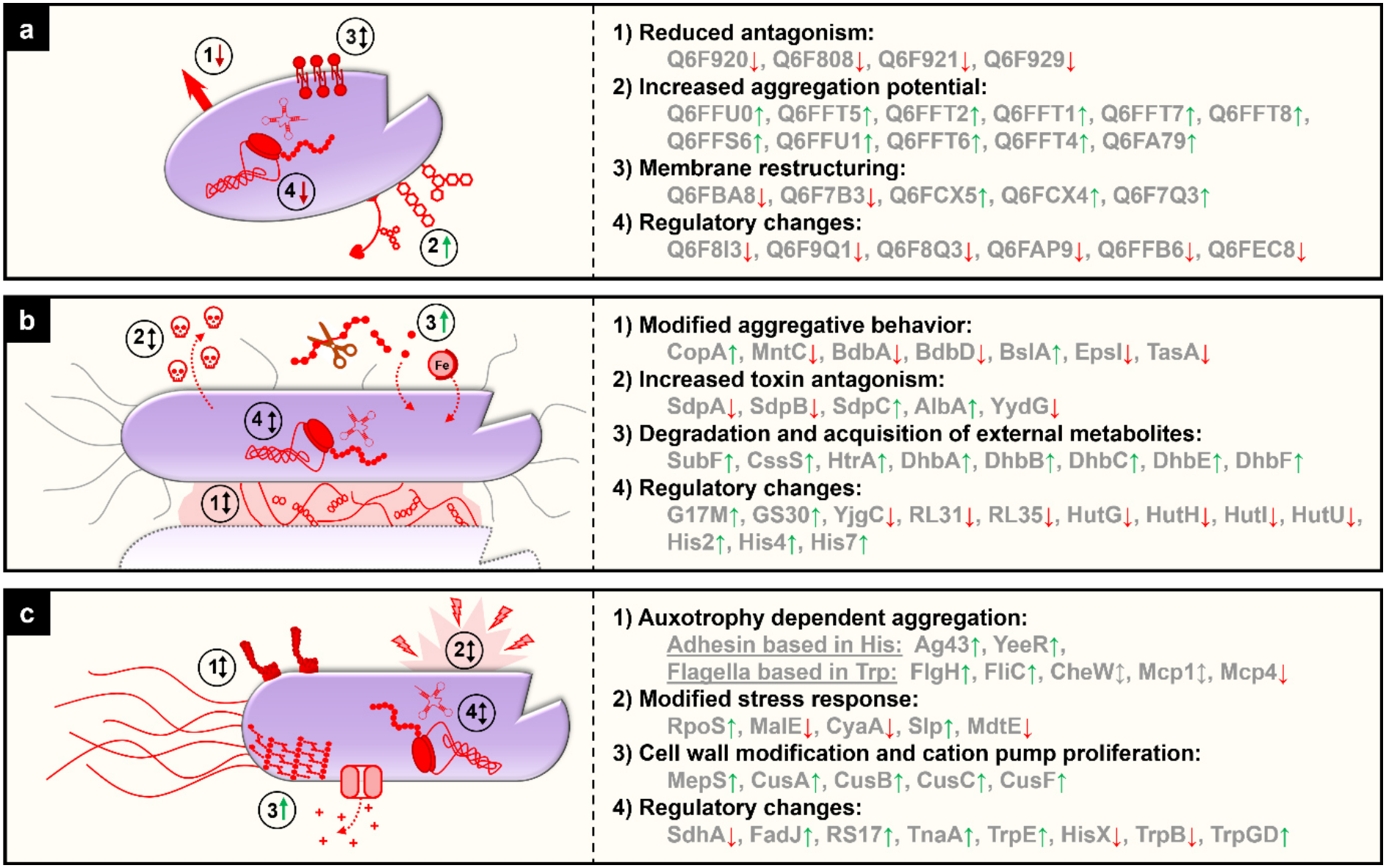
Metabolic auxotrophies induce a remodelling of the proteome to enable nutrient acquisition from donor strains. The proteomes of histidine- and tryptophan-auxotrophic mutants (purple cells) of **a** *A. baylyi*, **b** *B. subtilis*, and **c** *E. coli* were analysed by comparing the profiles of monocultures that were exposed to low (2-10 µM) and high (150 µM) levels of amino acid supplementation (i.e. both histidine and tryptophan). Statistically significant and biologically meaningful proteomic alterations were identified and grouped by function. Identified patterns are summarized graphically (left) and listed in detail (right) with arrows indicating the direction of change. Cutouts in the upper right corner of the cell outlines are a stylised representation of metabolic auxotrophy. Source data of the individual strains are provided as Source Data files.

In contrast, all three genetic backgrounds of *Bacillus* analysed (i.e. prototrophic and His- and Trp-auxotroph) consistently showed a differential abundance of proteins involved in biofilm formation, such as an increased production of enzymes involved in the biosynthesis of exopolysaccharides as observed in the corresponding auxotrophic strains (Fig. 4b, Supplementary Fig. 4b, Source data 2). These changes suggest that *B. subtilis* auxotrophs are predisposed to increase cell-cell aggregation upon amino acid starvation. However, this effect was not directly observed in the microscopy analysis, which was likely due to concurrent lysis of aggregation partners. This interpretation aligns with the observed increase in the production of sporulation delaying protein (hereafter: SDP), as evidenced by an elevated synthesis of the key protein SdpC^29,30^. SDP is a *B. subtilis*-specific bacteriocin that induces cell lysis in non-sporulating *B. subtilis* cells as well as in susceptible Gram-positive and Gram-negative bacteria. Indeed, lysed and lysing cells were commonly detected when auxotrophs of *B. subtilis* were cocultured with any of the other focal species (Fig. 4b, Supplementary Figs. 2 and 4b, Source data 2). Complementary to these alterations, an increased capacity for extracellular protein degradation was detected. Moreover, in the tryptophan auxotrophic strain, enhanced biosynthesis of the siderophore bacillibactin was observed (Fig. 4b, Supplementary Fig. 4b, Source data 2). Additionally, altered abundances of large ribosomal subunit proteins and a switch from histidine anabolic to catabolic metabolism, which is likely linked to external histidine supplementation, were detected across all backgrounds. Besides this, tryptophan auxotrophy led to an increased level of stress-response proteins (Fig. 4b, Supplementary Fig. 4b, Source data 2). However, no regulatory alterations were observed in the Spo, Cot, or Ssp protein families, which are typically associated with sporulation. This observation suggests that the previously detected changes in SDP production are likely not linked to active sporulation. Instead, these alterations reflect most probably a strategy of indiscriminate killing of neighbouring cells to scavenge nutrients from lysed cells. The simultaneous induction of biofilm restructuring processes indicates an altered aggregative behaviour that is likely linked to this scavenging behaviour as well.

In the case of *E. coli*, each of the two auxotrophic and the prototrophic strain responded differently to amino acid deprivation. The histidine auxotroph strongly overexpressed the self-recognizing adhesin Ag43, a protein well-known to facilitate auto-aggregation. In contrast, the tryptophan auxotroph upregulated flagella biosynthesis, while simultaneously increasing the production of proteins involved in chemotaxis and signal transduction (Fig. 4c, Source data 3). These findings suggest that both auxotrophs enhanced their aggregative capabilities, while achieving this through distinct molecular mechanisms. Furthermore, both auxotrophs showed an altered response to pH stress, with the tryptophan auxotroph additionally displaying a modified oxidative stress response (Fig. 4c, Source data 3). Without amino acid supplementation, both auxotrophs and the prototrophic strain restructured their cell wall through murein modification, which is associated with the insertion of new glycan strands enabling cell wall expansion. Simultaneously, an intensified biosynthesis of cation pumps was observed under these conditions (Fig. 4c, Source data 3). The combination of a structurally changed surface with increased cation pump abundance points to altered cell surface properties that can facilitate cell-cell attachment^31^, potentially reflecting a behavioural adaptation to enhance metabolic exchange. Apart from these findings, regulatory changes in the butanoate metabolism and in the histidine and tryptophan biosynthetic pathways were identified, which were likely due to the amino acid auxotrophies triggered by the deletion of *hisD* and *trpB* (Fig. 4c, Source data 3). Together, these findings demonstrate that cell-cell aggregation is a key component of the nutrient stress response of *E. coli*. This is particularly reflected in the redundancy of the underlying molecular mechanisms, which are employed depending on the genetic and metabolic constitution.

## Discussion

Auxotrophic bacteria are abundant in natural microbial communities^6,7,32^. However, given that the environmental availability of growth-essential metabolites is likely subject to constant fluctuations^16,33,34^, it remains generally unclear how auxotrophic mutants persist during periods of nutrient deprivation. We addressed this question by systematically comparing the behaviour of auxotrophic and prototrophic strains of five bacterial species. Manipulating the environmental availability of amino acids allowed us to experimentally modify the degree, to which the growth of auxotrophs depended on cocultured bacteria to supply the required nutrients. Our results show that prototrophic genotypes generally sustained the growth of cocultured auxotrophs (Fig. 1a), a finding that could not be explained by the relative abundance of amino acids prototrophic genotypes released into the extracellular environment (Supplementary Table 4). Instead, auxotrophic recipients showed a strong tendency to spatially associate with other co-occurring cells, likely to reduce the spatial distance between them (Fig. 2). These behavioural changes coincided with elevated concentrations of the alarmone (p)ppGpp in amino acid-deprived auxotrophs (Fig. 3), suggesting a potential involvement of the stringent response. Finally, quantitatively analysing proteomic changes in nutrient-deprived auxotrophic genotypes identified candidates of the molecular mechanisms that likely allowed them to derive amino acids from donor cells (Fig. 4).

Our study aimed to identify the strategy auxotrophic bacteria use to compensate for their inability to autonomously produce certain essential metabolites. Pairwise coculture experiments in a shaken liquid environment between the auxotrophic and prototrophic strains revealed that prototrophs commonly supported the growth of cocultured auxotrophs (Fig. 1). However, amino acid concentrations in the extracellular environment were too low to explain the observed growth (Fig. 1, Supplementary Table 4). We therefore infer that the physical aggregation shown by auxotrophic types of both *E. coli* and *B. subtilis* (Fig. 2) likely represents a survival strategy facilitating the emergence of metabolic interactions. Bringing cells into close spatial proximity allows auxotrophic cells to consume metabolites prototrophic donors release into the extracellular space before these compounds are lost by diffusion and advection in shaken liquid environments.

Our interpretation that spatial proximity is vital for an efficient transfer of metabolites between cells is in line with previous studies that analysed metabolic cross-feeding interactions between bacteria in flow cells^35^ or agarose beads^18^, which similarly identified short-range interactions and microgradients as central factors in the successful establishment of metabolic interactions. However, our work extends this logic by demonstrating that even in turbulent liquid environments that lack the spatial structure provided by abiotic surface structures or biofilms, the formation of multicellular aggregates (Figs. 2 and 4) can enhance the exchange of metabolites between cells, thus overcoming the limitations imposed by convection.

Quantifying aggregation among planktonic cells represented a particular methodological challenge, as established approaches for analysing bacterial clustering generally require spatial structures such as surface-attached biofilms^36,37^. Consequently, these techniques cannot be applied to study the formation of multicellular aggregates in a shaken, liquid medium. However, given that bacteria, which inhabit aqueous environments, commonly form free-floating cell clusters^38^, the newly developed method will likely prove valuable to investigate the aggregation dynamics of cells in these systems as well.

Having established that nutrient-deprived auxotrophs actively seek proximity to potential donors, we next sought to identify the regulatory signals underlying this behavioural change. Finding an intracellular accumulation of the alarmones (p)ppGpp in amino acid-deprived auxotrophs across all five species (Fig. 3) identified the stringent response as a likely mechanism. Guanosine tetra- and pentaphosphate are key regulators of the stringent response - a central cellular pathway, which is activated upon amino acid starvation and which governs physiological adaptations to nutrient stress by adjusting the expression of genes involved in metabolism, protein biosynthesis, cell division, and biofilm formation^25,27,39,40^. While observing an increased abundance of (p)ppGpp does not allow us to infer causality directly, the well-established link between the stringent response and these cellular processes suggests that this intracellular signal likely contributed to the changes observed at the cellular (Fig. 2) and proteome level (Fig. 4).

Interestingly, different auxotrophic strains employed distinct mechanisms to achieve aggregation, with the specific nutrient acquisition strategies depending on the species and the identity of the auxotrophy-causing mutation (Fig. 4). In Gram-negative species such as *E. coli* and *A. baylyi* (Fig. 4a, c), auxotrophs decreased their investment in antagonistic behaviours^41^ and altered their membrane composition and transmembrane metabolic flux, pointing towards an increased exchange of metabolites with the environment^31,42,43^. In contrast, the Gram-positive *B. subtilis* pursued a fundamentally different, more antagonistic strategy (Fig. 4b, Supplementary Fig. 4b). Combining structural adjustments of biofilm-related components with an upregulation of the cannibalism toxin SDP caused lysis of surrounding cells thus enabling the scavenging of liberated compounds^29,30^. This nutrient acquisition strategy also explains the contrasting pattern observed between conditions: while in monoculture *Bacillus* auxotrophs increased their aggregative behaviour, they reduced their self-clustering behaviour in cocultures and did not show the anticipated increase in aggregation with partner cells (Fig. 2). This behaviour is strikingly similar to other predation-like strategies previously observed in other *Bacillus* strains^44^ and it is clearly distinct from the more neutral nutrient acquisition mechanisms employed by *E. coli* and *A. baylyi*. This mechanistic diversity indicates that there is not a single, universal mechanism auxotrophic bacteria use to derive growth-essential metabolites from other bacteria. Instead, different species evolved different solutions to solve the same ecological problem.

Our finding that nutrient limitation actively promotes cell-cell aggregation in auxotrophic bacteria has consequences that potential reach much further than the mere exchange of nutrients between donors and recipients. Growth in a spatially structured organisation is well known to strongly affect the ecology and evolution of the strains involved. In the case of beneficial metabolic interactions, spatial structure can result in the emergence of positive fitness-feedbacks between interacting bacteria that can intensify metabolic dependencies^45^ and even result in the formation of cooperative interaction networks^15,46,47^. The resulting spatial organization of microbial communities does therefore not only affect the stability of the obligate metabolic interactions, but potentially also shape the evolutionary trajectory of the strains involved^47^.

Together, our results demonstrate that auxotrophy-causing mutations commonly induce cell-cell aggregation. The fact that this pattern was observed across different bacterial species suggests cell-cell aggregation is likely a common mechanism bacteria use to compensate their metabolic deficiencies. Thus, by generating spatial proximity to potential metabolite donors, auxotrophs can increase access to external metabolites either through utilizing amino acids released from other cells or by engaging in antagonistic interactions to scavenge metabolites from lysed cells. As spatial associations are unspecifically formed within and between bacterial species, they can give rise to mutualistic relationships^48^ that, in the long-run, might evolve into even tighter, more cooperative interactions^49^. Given the ubiquity of auxotrophy-causing mutations in natural microbial communities^1,6,7^, it is likely that the resulting intercellular interactions strongly contribute to structuring bacterial communities such as the one in the human gut^50,51^ or soil microbiomes^52–54^. The newly gained insights will help to understand the ecological stability of natural and synthetic microbial communities and, in this way, contribute to the rational development of microbial consortia with desired functional properties.

## Materials and Methods

### Bacterial strains

Experiments were performed with thirteen strains that belonged to five different bacterial species. These included *Acinetobacter baylyi* ADP1, *Bacillus subtilis* DK1042 (NCIB 3610 *comI*^Q12L^), *Escherichia coli* BW25113, *Pseudomonas fluorescens* SBW25, and *Shewanella oneidensis* MR1. Of each species, both the prototrophic wild-type strain and mutants that were auxotrophic for one of the two amino acids histidine and tryptophan were used. Auxotrophic mutants were genetically engineered in previous studies (see Supplementary Table 1 for details).

### Fluorescence labelling

All prototrophic and auxotrophic strains of *B. subtilis* DK1042 (i.e. WT, His, Trp) were fluorescently labelled using the *phyGFP* and *phymKATE2* plasmid (Supplementary Table 8). Genome-integrating plasmids confer resistance to chloramphenicol when introduced into *B. subtilis* strains via natural competence (see Supplementary Method 1). The fluorescent markers integrate at the *amyE* locus via homologous recombination. The resulting fluorescently labelled strains constitutively expressed the corresponding reporter gene^55^.

All *E. coli* BW25113 variants (hereafter: Ec-WT, Ec-His, Ec-Trp) were fluorescently labelled using the *pMRE-Tn7-132* and *pMRE-Tn7-136* plasmid (see Supplementary Table 8), which both confer resistance to the two antibiotics ampicillin and chloramphenicol. These plasmids were introduced into *E. coli* strains via electro transformation (see Supplementary Method 2). In contrast, auxotrophic and prototrophic strains of *A. baylyi* ADP1 (hereafter: Ab-WT, Ab-His), *P. fluorescens* SBW25 (hereafter: Pf-WT, Pf-Trp), and *S. oneidensis* MR1 (hereafter: So-WT, So-His, So-Trp) were fluorescently labelled by introducing the two plasmids *pMRE-Tn7-142* and the *pMRE-Tn7-146* plasmid (see Supplementary Table 8) via conjugation utilizing *E. coli* S17-1 as a donor strain as described in Schlechter et al. (2018)^56^. Both plasmids conferred resistance to ampicillin, chloramphenicol, and gentamicin. The respective *pMRE-Tn7* plasmids are designed to facilitate insertion of the fluorescent marker genes at the *attTn7* attachment sites via the included Tn7 transposon. Plasmids were not counter-selected throughout the experiments, thereby enabling their retention in *E. coli* and *S. oneidensis*. The corresponding cells showed increased expression levels of the fluorescent protein thereby facilitating microscopic analyses. In *P. fluorescens* and *A. baylyi*, however, the plasmid could not be stably maintained, as the pSC101 origin of replication does not function in these species. The resulting fluorescently marked strains constitutively expressed the corresponding fluorescent proteins^56^.

### Culture conditions

All experiments were performed in 48 deep-well plates (maximal volume: 4 ml, Thermo Scientific Nunc) using minimal medium for *Azospirillum brasilense* (MMAB) without or with supplementation with the two amino acids histidine and tryptophan (150 µM each). MMAB was prepared as described by Vanstockem et al. (1987)^57^, but biotin was not supplemented and glucose (2.5 g l^−1^) and N-acetylglucosamine (2.5 g l^−1^) were used as carbon source instead of sodium malate.

To prepare liquid precultures, individual colonies were picked from lysogeny broth (LB) agar plates and inoculated into sterile screw cap tubes (Sarstedt). For this, amino acid-supplemented MMAB that additionally contained 2 % (v/v) LB medium was used to achieve homogeneous growth of all strains. Precultures were incubated overnight at 30 °C and shaking conditions (200 rpm). To remove residual media components after incubation, precultures were washed once by centrifuging (4,200 rpm, 20 min), then decanting, and finally resuspending cells in unsupplemented MMAB. Subsequently, the optical density of the cell suspension was determined at 600 nm (hereafter: OD_600nm_) and adjusted to 0.1 by dilution. Corresponding OD_600nm_ measurements of 200 µl samples were performed in 96-well microplates (Greiner Bio-One) using a FilterMax F5 microplate reader operated with SoftMax Pro 7 software (Molecular Devices). To initiate monocultures, 80 µl of such density-adjusted precultures were inoculated into 1.92 ml of test medium in 48-deep-well plates, while for cocultures, 40 µl of each preculture were added instead. Unless stated otherwise, all experiments described in this study were initiated at an initial OD_600nm_ of 0.004.

In some experiments, MMAB with different levels of amino acid supplementation was used. As indicated above, maximal levels of amino acids added to cultures were 150 μM for both histidine and tryptophan and these concentrations were based on a previous study^8^. Starvation conditions were implemented by providing limiting amino acid concentrations that ranged between 2 µM and 100 μM of histidine and tryptophan (i.e. low amino acid concentration) or by adding no amino acids at all (i.e. no amino acid supplementation), as specified in the corresponding experiment. Whenever selection was required, MMAB agar plates were additionally prepared with 77,37 µM chloramphenicol. All media components were purchased from VWR International GmbH (Darmstadt, Germany), Carl Roth GmbH & Co. KG (Karlsruhe, Germany), or Sigma-Aldrich (Darmstadt, Germany).

### Growth support of auxotrophs by prototrophs

To determine whether the focal prototrophic strains can support the growth of auxotrophic genotypes in coculture, precultures of eight individual colonies of each corresponding strain background (Supplementary Table 1) were prepared. In these experiments, the auxotrophic strains contained the fluorescence plasmids conveying resistance to chloramphenicol. Monocultures and pairwise cocultures consisting of an auxotrophic and a prototrophic strain were performed in all possible combinations. Both kinds of cultures were inoculated in unsupplemented and fully supplemented medium and incubated for 24 hours. The number of colony-forming units (CFUs) was determined immediately after inoculation and at the end of the experiment (i.e. after 24 h) by drop-plating. For this, 15 µl of the diluted cultures were spotted on MMAB plates either without supplementation or containing 150 µM of both amino acids as well as 77,37 µM chloramphenicol. Prototrophic and auxotrophic strains were distinguished using the chloramphenicol resistance. The corresponding growth was quantified as the fold-change in CFU count, calculated by dividing the individual number of CFUs after 24 h by those at 0 h, in order to capture both positive and negative growth trends. The resulting values were normalized by subtracting the fold-change in CFU count of the focal strain under unsupplemented monoculture conditions from the corresponding fold-change it reached under coculture conditions. Normalization thereby used matching replicates between mono- and coculture.

### Amino acid measurements

To quantitatively determine the amount of amino acids the five prototrophic strains had released into the extracellular environment during growth (see Supplementary Table 1), four independent cultures of each species were incubated in MMAB without amino acid supplementation. At their mid-exponential growth phase (T_mid_ timepoint, see Supplementary method 3), cultures were centrifuged (4,200 rpm, 15 min, 4 °C) and the supernatant containing the externalized amino acids was collected and filtered through an AcroPrep Advance filter plate (96-well, 0.2 µm Supor membrane; Pall Corporation). 50 µl of the cell-free supernatant were derivatised using the dansyl chloride method^58,59^ and amino acid concentrations were quantified via LC-MS/MS on a Shimadzu HPLC system, as described elsewhere^60^. The resulting data was analysed using the *Sciex OS 4.0* software (SCIEX). All chemicals required for the preparation and measurement of LC-MS/MS samples were purchased from Carl Roth GmbH & Co. KG (Karlsruhe, Germany), while amino acid standards were obtained from Panreac AppliChem (Darmstadt, Germany).

### Sample preparation for fluorescence microscopy

Fluorescence microscopy images were quantitatively analysed to determine cell-cell distances in mono- and cocultures of auxotrophic and prototrophic genotypes. For this, all possible monocultures and pairwise cocultures of the prototrophic strains of the five bacterial species and the two auxotrophic strains of *B. subtilis* and *E. coli* were examined (Supplementary Table 1). Experimental conditions included different levels of amino acid supplementation to expose cells to amino acid deprivation or excess. In these experiments, prototrophic strains typically carried the green fluorescence reporter, except for *A. baylyi,* which was labelled with red fluorescence instead. Accordingly, auxotrophic strains carried the red fluorescence reporter, except in cocultures with *A. baylyi*, where they were phenotypically marked with a green fluorescence.

Monocultures of prototrophic strains and pairwise cocultures were grown in MMAB with high levels (150 µM of both histidine and tryptophan) or without amino acid supplementation. In contrast, monocultures of auxotrophs were grown with high (150 µM of both histidine and tryptophan) and low levels of amino acid supplementation (2 µM for Bs-Trp and 10µM for Bs-His, Ec-His, and Ec-Trp of both histidine and tryptophan). Of each treatment group, four replicate cultures were sampled at the T_mid_ timepoint (see Supplementary Method 3). For this, OD_600nm_ was measured without prior pipet-mixing, to prevent the disruption of potential aggregates by shearing forces. Based on the resulting OD_600nm_ values, a specific volume of the focal culture (see Supplementary Table 9) was transferred into chambered microscopy slides (µ-Slide 8 well ibiTreat, ibidi Cells in Focus) using wide orifice tips (loose wide orifice 200 µl tip, Starlab), thereby minimizing the risk of overloading the slides with excess cells, while protecting potential aggregates from destructive shearing forces. Each of the chambers already contained 194.4 µl of a fixation solution made of MMAB mixed with 0.45 % glutaraldehyde (aqueous glutaraldehyde EM grade 25 %, Electron Microscopy Sciences). Bacterial cells were fixed in this solution (∼200 µl) for 50 minutes. Then, 22.2 µl of a 10 % w/v aqueous casamino acid solution (Bacto™ Casamino Acids, Thermo Fisher Scientific Inc.) was added and incubated for 10 min to quench any remaining fixative. Subsequently, 150 µl of the ∼222.2 µl in each chamber were carefully removed by pipetting and slowly replacing the fixing agent with fresh MMAB without glutaraldehyde. This procedure prevented artifacts from overfixation and strongly reduced potential autofluorescence caused by excess glutaraldehyde. To minimize ice crystal formation and freezing damage, samples were rapidly frozen by placing them on an aluminium alloy cooling block on dry ice for 3 minutes. Subsequently, samples were stored at -20 °C and thawed only once prior imaging.

### Fluorescence microscopy and image processing

For confocal spinning disk microscopy, we used a fully motorized microscope based on an inverted microscope stand (Zeiss Cell Observer Z1) combined with a spinning disc unit (CSU-X1, Yokogawa). The spinning disk unit was coupled to a 4-line laser combiner (405 nm, 488 nm, 568 nm, 647 nm) for fluorescence excitation. Fluorescence signals were imaged through a 63x oil immersion objective (Alpha Plan-Apochromat, Zeiss) onto a sCMOS camera (ORCA-Flash V3, Hamamatsu). The camera adapter introduces an additional 1.2x magnification, resulting in a final pixel size of 86 nm. Fluorescence signals were filtered by a 4-line polychroic filter (405 nm/ 488 nm/ 568 nm/ 647 nm) plus a dualbandpass emission filter (Zeiss) for 500-554 nm (GFP, sGFP2) and 615-675 nm (mKATE2, mCardinal). Image acquisition was conducted with the Zeiss Zen 2.6 software in sequential scanning mode. To determine regions of interest within each coverslip chamber, an overview image (3.1323 mm x 3.1323 mm, 30 x 30 single images with 10 % overlap) was generated and 15 independent imaging positions (115.6 µm x 115.6 µm) within this area were selected. The selection of imaged regions was based on three criteria. First, the imaging position should be representative of the patterns seen in the overview scan. Second, where possible, the imaging position should contain at least five cells of each of the focal strains included in the respective sample. Third, the imaging position should not contain too many cells, to prevent the detection of false-positive clustering events caused by overlapping cells.

From each selected position, a Z-stack was acquired (0.35 µm between planes) and the resulting images were post-processed using Huygens Professional 23.10 (Scientific Volume Imaging B.V.) to perform deconvolution of fluorescence channels including chromatic aberration correction. Resulting images were converted into .ims files using ImarisFileConverter 9.5.1 (Oxford instruments) and then analysed with Imaris 9.5.1 (Oxford instruments) and Matlab R2024b (MathWorks). For this, images were blurred using a gaussian filter and signal bleed-through was corrected using the channel arithmetic method. Surface and spot objects of the resulting cell signals were generated and the distances between spots were calculated. Additionally, the composition of cell clusters consisting of touching cells was determined by splitting spots into surface objects. Applied Matlab scripts are based on open access scripts from Bitplane (Oxford instruments) and were modified with the assistance of the large language model Claude Sonnet 4.5 (Anthropic PBC). All scripts and Imaris analysis protocols are available at https://doi.org/10.5281/zenodo.25088741.

### Distance to nearest-neighbour analysis via Monte Carlo simulation

To examine cell-cell aggregation, a distance to nearest-neighbour analysis was performed using the fluorescence microscopy images. To this end, experimental distances were statistically compared to simulated distance distributions assuming a random spatial organization of cells. Random spatial distributions were generated using Monte Carlo simulations. As input parameters, the experimentally determined cell numbers, cell identities, and their respective z-positions were retained, while x-y coordinates were randomized within the defined area of the sample images, assuming spatial independence.

For each sample, 10,000 independent simulations were performed. Within each simulation, the shortest Euclidean distance to the nearest neighbouring cell was calculated for every individual cell. For cocultures, nearest-neighbour distances were calculated separately for (i) cells of the same type (hereafter: *self-clustering*) and (ii) cells of the opposite type (hereafter: *partner-clustering*). Due to the absence of a partner strain in monocultures, only the category of self-clustering was determined. For each simulation, the resulting nearest-neighbour distance distribution was compared to the corresponding experimentally determined distribution. Statistically significant deviation from a random organization was assessed using a one-sided Mann-Whitney U test with a significance level of 0.05. Data generated from samples containing less than five cells were removed, as the Mann-Whitney U test is not appropriate for such small sample sizes. The result of the 10,000 individual comparisons per strain and clustering category, within each sample, is a single value (hereafter: *clustering likelihood*), which describes the proportion of these comparisons in which the biological distribution of nearest-neighbour distances was significantly shifted towards smaller values compared to the corresponding simulated distribution. The resulting clustering likelihood values range from 0, indicating that the focal strain never showed significant differences indicative of the corresponding aggregative behaviour (i.e. self-clustering or partner-clustering), to 1, indicating that such a significant difference was found in every one of the 10,000 comparisons. The clustering likelihood thereby reflects how consistently the focal strain exhibits a given aggregative behaviour in a sample. All simulations and statistical analyses were implemented in Python 3.13.9 (Python Software Foundation). Parallel computation was integrated into these scripts with the assistance of Claude Sonnet 4.5 (Anthropic PBC) to ensure efficient processing of simulation runs. Scripts were executed in Visual Studio Code 1.106.0 (Visual Studio Code) and are available at https://doi.org/10.5281/zenodo.25088741.

### Determination of clustering propensity

Clustering propensity in response to amino acid starvation was calculated as the change in aggregative behaviour exhibited by a given genotype cultivated with or without/ with low levels of amino acid supplementation. To this end, the clustering likelihood values of up to 60 samples for a given genotype were statistically compared between both cultivation conditions using a two-sided Mann-Whitney U test. The statistical significance of this comparison, together with the direction and effect size of the difference between both conditions, determined the clustering propensity value, which ranged from significantly decreased (-1), over non-significant differences (0), to significantly increased (+1) levels of the specific aggregative behaviour. Clustering propensity thus indicates how this genotype’s aggregative behaviour (i.e. self-clustering, partner-clustering) differs between two regimes of amino acid availability. Since strains might behave differently in coculture with each of the five different potential donor strains, individual clustering propensity values were summed up to derive a generalized measure of the behavioural shift exhibited by the focal genotype. The corresponding clustering propensity values can therefore take integer values between -5 and +5.

### Determination of (p)ppGpp-levels

To determine whether starvation for amino acids results in an upregulation of the alarmone (p)ppGpp, four independent cultures of each genotype were precultured as described before (Supplementary Table 1). From these, sixteen technical replicates were generated in 48 deep-well plates by inoculating 80 µl of density-adjusted precultures into 1.92 ml MMAB under either low (i.e. 10 µM histidine and tryptophan of both, except for Bs-Trp using 2 µM and Pf-Trp using 100 µM) or high (i.e. 150 µM of both histidine and tryptophan) levels of amino acid supplementation. Following incubation until the T_mid_ timepoint (Supplementary Method 3), technical replicates were pooled. The OD_600nm_ of the four corresponding biological replicates was measured to determine the sample volume required for the subsequent extraction. This assessment was based on previous test experiments, in which the expected (p)ppGpp concentrations were determined (Supplementary Table 10). Additionally, the number of CFUs per culture was quantified by drop-plating 15 µl of the diluted cultures on LB agar plates and counting the corresponding colonies.

The extraction of cell-internal (p)ppGpp-levels was performed as described by Ihara et al. (2015)^61^, starting directly from the formic acid-based cell lysis. In deviation from this protocol, the whole solid-phase extraction procedure was performed at 4 °C via OASIS® WAX 1-cc Vac cartridges (Waters). This step was necessary to reduce potential unintended degradation of (p)ppGpp due to the prolonged run time associated with higher sample volumes. The eluate of each sample was collected, lyophilized, and resuspended in 70 µl water prior filtration through NocleoSpin® plasmid columns (Macherey-Nagel). As an internal standard, 1 µl Tenofovir (69.64 µM; Sigma-Aldrich) was mixed with 40 µl of the corresponding effluents and transferred to an ND8 screw glass vials with micro inserts (Chroma Globe). For LC-MS/MS analysis, 1 µl of these samples was separated on an XBridge BEH Amide (2.1 mm x 150 mm, 2.5 µm) column (Waters) and measured in a Shimadzu Nexera XR LC-20 with a QTrap5500 mass spectrometer (AbSciex). Elution from the column was performed following a specific gradient (Supplementary Table 11) and using a constant flow rate of 300 µl min⁻¹. Mobile phase A and B consisted of 10 mM ammonium acetate in acetonitrile / H₂O (A: 95:5 v/v and B: 50:50 v/v), mixed 1:1,000 with InfinityLab deactivator additive (Agilent Technologies). Corresponding MS parameters were: ion source gas: 1: 50 psi, ion source gas 2: 70 psi, curtain gas: 25 psi, collision activated dissociation gas (CAD): 6, source temperature: 550°C, ion spray voltage (IS): 4 kV, tenofovir: 286.053 → 133.900 m z^-1^, ppGpp: 601.852 → 424.000 m z^-1^, pppGpp: 681.760 → 424.000 m z^-1^. A calibration curve was generated by analysing (p)ppGpp across a range of concentrations and the resulting data were analysed using the Sciex OS 4.0 software (SCIEX).

### Determination of proteomic alterations

Proteome analyses were performed to identify changes in the abundance of proteins when the focal strains were experiencing amino acid deprivation. In this way, both the molecular mechanisms underlying the observed behavioural changes and their potential role for the survival of auxotrophic strains could be identified. These analyses focused on the three species *Acinetobacter baylyi*, *Bacillus subtilis*, and *Escherichia coli*, for which comprehensive and well-curated protein sequence databases are available.

#### Preparation and measurement of proteomic samples

To conduct mass spectrometric analyses, five independent cultures of the prototrophic and the auxotrophic strains of *A. baylyi*, *B. subtilis*, *E. coli* (Supplementary Table 1) were used. From each preculture, eight technical replicates were inoculated in 48 deep-well plates. For this, 80 µl of the density-adjusted precultures were inoculated into 1.92 ml MMAB with low (i.e. 10 µM of both histidine and tryptophan, except for Bs-Trp using 2 µM) or high levels of amino acid supplementation (i.e. 150 µM of both histidine and tryptophan). After incubation until the T_mid_ timepoint (Supplementary Method 3), technical replicates were pooled and three of the five cognate replicates were used for the subsequent extraction. To avoid proteome-altering reactions, all media and samples were kept on ice during the extraction.

First, cells were pelleted using a pre-cooled centrifuge (4 °C, 4,200 rpm, 20 minutes), the resulting supernatant was decanted, and cell pellets were resuspended in fresh phosphate-buffered saline (PBS) without amino acids. OD_600nm_ of the resulting samples was measured. To determine the amount of each sample required for mass spectrometry measurements, two different approaches were used to prevent clogging the chromatography column by overloading and to standardize the amount of cells used. For *E. coli* strains, the sample volume needed was calculated using the formula:

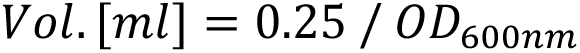

This formula represents a final protein content of 25 µg protein per sample and is based on prior experience. For *B. subtilis* and *A. baylyi* samples, the protein content was determined with the Pierce™ BCA Protein Assay Kit (Thermo Fisher Scientific Inc.) using bovine serum albumin (BSA) as standard following the manufacturer’s instructions. With this, the required sample volume could be determined based on the protein content measured.

Individual sample volumes were aliquoted, centrifuged (4 °C, 12,000 rpm, 5 minutes), and the supernatant was removed by pipetting. The pellet was frozen by placing the sample in an aluminium alloy cooling block on dry ice and subsequently storing it at -80 °C. Proteomic samples for mass spectrometric analysis were extracted from these pellets using the iST sample preparation kit (PreOmics GmbH). The following adjustments were made to the protocol provided by the manufacturer: (i) the heating step was extended to 5 minutes to ensure complete cell lysis (step # 1.1. in the original protocol), (ii) samples were transferred to the cartridge after step 2.3 for easier handling (# 1.5.), (iii) samples were incubated for two hours (# 2.2.), (iv) the flow-through was discarded after centrifugation to prevent contamination of the cartridge’s bottom by residual reagents or biological material (# 3.2.), and (v) samples were pre-frozen in liquid nitrogen and lyophilized (# 3.7).

The dried peptides of three samples per condition (n = 3) were resuspended in LC-Load, resulting in a protein concentration of 100 ng µl^-1^ each. 1 µl was used to perform reversed-phase chromatography on a Thermo Ultimate 3000 RSLCnano system connected to a timsTOF HT mass spectrometer (Bruker Corporation) through a CaptiveSpray ion source. Peptides were separated on an Aurora Gen3 C18 column (25 cm x 75 µm x 1.6 µm) with CSI emitter (Ionoptics) at temperature of 40 °C. Elution of peptides from the column was realized via a linear gradient of acetonitrile from 2-35 % (in water with 0.1 % formic acid) for 44 min at a constant flow rate of 300 nl min^-1^ following a 7 min increase to 50 % and finally 4 min to reach 85 %. Eluted peptides were directly electro-sprayed into the mass spectrometer at an electrospray voltage of 1.5 kV and 3 l min^-1^ dry gas. The MS settings of the timsTOF were adjusted to positive ion polarity with a MS range from 100 to 1,700 m z^-1^. The ion mobility was ramped from 0.7 to 1.5 V s cm^-2^ in 100 ms. The accumulation time was also 100 ms. The scan mode was set to DDA-PASEF and 10 PASEF ramps per cycle resulted in a duty cycle time of 1.17 s. The target intensity was adjusted to 14,000, the intensity threshold to 1,200. The dynamic exclusion time was 0.4 min to avoid repeated scanning of precursor ions and their charge state was limited from 0 to 5.

### Analysis of proteomic samples

The acquired raw data were loaded to PeaksOnline (Version 12, Bioinformatics Solutions Inc.) and analysed with the PeaksOnline workflow (DeNovo and DB Search) with precursor mass error tolerance of 15 ppm, fragment mass error tolerance of 0.5 Da, CSS error tolerance of 0.05, and a missed cleavage of 2. As modification, carbamidomethylation (C, fix) and oxidation (M, variable) was chosen. The corresponding reference databases for protein identification were the NCBI database of *A. baylyi* ADP1 (taxonomy_id: 62977, nonredundant, 3,351 sequences, RefSeq as of November 2024) and the UniProt databases of *B. subtilis* 168 (taxonomy_id:224308, reviewed, 4,191 sequences, Swiss-Prot as of November 2023) and *E. coli* K12 (taxonomy_id:83333, reviewed, 4,530 sequences, Swiss-Prot as of November 2023). The results were filtered for peptides with an FDR of 1 % for proteins by the -10 lg P of 20. Additionally, protein abundances were normalized by dividing the results of the focal group with low amino acid supplementation by those of the fully supplemented reference group, generating a ratio. Correspondingly, differentially expressed proteins with ratios below 0.5-fold and above 2-fold change were deemed significant in terms of biological relevance. Furthermore, minimum (0.015-fold change) and maximum (64-fold change) ratio cut-offs were applied to prevent issues arising from division by zero.

### Classification of relevant proteins

In order to identify relevant proteins in the results of the proteome analysis, the existing literature on cell adhesion, biofilm formation, and auxotrophy-induced alterations was studied for each of the analysed strains. Through this, an extensive list of relevant proteins previously identified in the literature was established (indicated by ^L^ in the Source Data Files 1-3). All proteins identified in this way were translated into the corresponding UniProt accession numbers and then cross-compared to the results of the proteome analysis. In this way, a set of proteins related to auxotrophic and aggregative behaviour was identified in the experimental data. To further extend the scope of the analysis, strongly deregulated proteins (ratio > 5-fold and ratio < 0.2-fold) were also examined (indicated by * in the Source Data Files 1-3) due to the potentially strong impact these differential regulations might have. All proteins classified as relevant via these procedures were then grouped together in clusters of connected functions by applying a STRING (Version 12.0, STRING Consortium 2025) analysis and these results were interlinked with the previously conducted literature study. The corresponding protein lists are available as source data files.

## Statistical analysis

Normal distribution of data was assessed using the Kolmogorov-Smirnov test and considered normally distributed when P > 0.05. Homogeneity of variances was verified using Levene’s test and considered homogeneous when P > 0.05. To determine the degree to which prototrophic wild type strains support the growth of auxotrophs, a one-sample Wilcoxon Signed-Rank test against zero was performed, where zero represents the normalized fold-change of the unsupplemented monoculture condition. To compare differences in growth support, aggregative behaviour (cross comparison of Monte Carlo simulation outputs, i.e. clustering likelihoods), and (p)ppGpp concentrations between two groups, a two-sided Mann-Whitney U test was applied, while comparisons across multiple groups were performed using a Kruskal-Wallis test with Benjamini-Hochberg correction. Growth support results pooled by auxotrophy were compared using a linear mixed-effects model with donor and recipient species as random factors. Growth support values were sign-log-transformed prior to analysis and fixed effects were tested using F-tests (Satterthwaite degrees of freedom). In general, P < 0.05 was considered as the threshold to identify a statistically significant difference. Statistical analyses were performed in SPSS (Version 28.0.1.1, IBM^®^), while Benjamini-Hochberg correction was applied using the software R 4.3.0^62^.

## Data availability

Data generated in this study is available as source data files (https://doi.org/10.5281/zenodo.25088741). Raw data from the microscopy and proteomic analyses, as well as the generated strains, are available from CK upon request.

## Code availability

The source code used for the data analysis in this study is available in the Zenodo repository (https://doi.org/10.5281/zenodo.25088741).

## Acknowledgements

The authors would like to thank all members of the Kostlab (past and present) as well as the SFB 944 and Michael Hensel for valuable discussion. We are grateful to Elias Schütte, Lukas Thomalla, and Anjana Prasad for their assistance with some of the experiments.

## Research funding

This work was financially supported by the German Research Foundation (DFG, Grant number: 180879236, SFB 944, P19, Z: C.K. and R.K.), German Research Foundation (DFG, Grant numbers: KO 3909/2-1, KO 3909/4-1, KO 3909/6-1, KO 3909/9-1), Volkswagen Foundation (Grant number: Az: 9B831), Hans Mühlenhoff Foundation, and the Swedish Research Council (Grant number: 2025-00173).

## Author contributions

Conceived the study: C.K. and B.P.

Designed the experiments: B.P., C.K., R.K., M.R.-E. and L.O.

Performed the experiments: B.P., J.F.A., S.P., S.S., S.W. and J.D.

Analysed the results: B.P., J.F.A., H.I., S.S., R.K., L.O. and J.D.

Interpreted the results: B.P., J.F.A., L.O. and C.K.

Wrote the manuscript: B.P. and C.K.

Amended the manuscript: B.P., C.K., H.I., R.K., S.W., J.F.A. and Á.T.K.

All authors have accepted responsibility for the entire content of the submitted manuscript and approved its submission.

## References

1. Kost, C., Patil, K. R., Friedman, J., Garcia, S. L. & Ralser, M. Metabolic exchanges are ubiquitous in natural microbial communities. Nat. Microbiol. 8, 2244–2252 (2023).

2. Thompson, L. R. et al. A communal catalogue reveals Earth’s multiscale microbial diversity. Nature 551, 457–463 (2017).

3. Falkowski, P. G., Fenchel, T. & Delong, E. F. The microbial engines that drive Earth’s biogeochemical cycles. Science 320, 1034–1039 (2008).

4. Walter, J. & Ley, R. The human gut microbiome: ecology and recent evolutionary changes. Annu. Rev. Microbiol. 65, 411–429 (2011).

5. Diaz-Colunga, J., Skwara, A., Vila, J. C., Bajic, D. & Sanchez, A. Global epistasis and the emergence of function in microbial consortia. Cell 187, 3108–3119 (2024).

6. Yousif, G. et al. Obligate cross-feeding of metabolites is common in soil microbial communities. Nat. Microbio. 11, 2436–2447 (2026).

7. Ramoneda, J., Jensen, T. B., Price, M. N., Casamayor, E. O. & Fierer, N. Taxonomic and environmental distribution of bacterial amino acid auxotrophies. Nat. Commun. 14, 7608 (2023).

8. D’Souza, G. et al. Less is more: selective advantages can explain the prevalent loss of biosynthetic genes in bacteria. Evolution 68, 2559–2570 (2014).

9. D’Souza, G. & Kost, C. Experimental evolution of metabolic dependency in bacteria. PLoS Genet. 12, e1006364 (2016).

10. da Silva Barreira, D., Poole, H., Bataglioli, R. A. & Hsu, B. B. Bacteriophage-mediated cell lysis externalizes a metabolically valuable nutrient to broadly modulate bacterial communities. ISME J. 20, wrag160 (2026).

11. Hao, Y.-Q., Li, B.-H., Chen, J.-Y., Shu, W.-S. & Zhao, X.-F. Bacterial necromass recycling promotes diversity maintenance in bacterial communities via resource partitioning. *Nat*. Ecol. Evol. 10, 580–593 (2026).

12. Morris, J. J. Black Queen evolution: the role of leakiness in structuring microbial communities. Trends Genet. 31, 475–482 (2015).

13. Finley, B. K. et al. Unraveling the influence of microbial necromass on subsurface microbiomes: metabolite utilization and community dynamics. ISME Commun. 5, ycaf006 (2025).

14. Smakman, F. & Hall, A. R. Exposure to lysed bacteria can promote or inhibit growth of neighboring live bacteria depending on local abiotic conditions. FEMS Microbiol. Ecol. 98, fiac011 (2022).

15. Stump, S. M., Johnson, E. C., Sun, Z. & Klausmeier, C. A. How spatial structure and neighbor uncertainty promote mutualists and weaken black queen effects. J. Theor. Biol. 446, 33–60 (2018).

16. Nguyen, J., Lara-Gutiérrez, J. & Stocker, R. Environmental fluctuations and their effects on microbial communities, populations and individuals. FEMS Microbiol. Rev. 45, fuaa068 (2021).

17. Berga, M., Székely, A. J. & Langenheder, S. Effects of disturbance intensity and frequency on bacterial community composition and function. PLoS One 7, e36959 (2012).

18. van Tatenhove-Pel, R. J. et al. Microbial competition reduces metabolic interaction distances to the low µm-range. ISME J. 15, 688–701 (2021).

19. Netzker, T., Shepherdson, E. M., Zambri, M. P. & Elliot, M. A. Bacterial volatile compounds: functions in communication, cooperation, and competition. Annu. Rev. Microbiol. 74, 409–430 (2020).

20. Hall-Stoodley, L., Costerton, J. W. & Stoodley, P. Bacterial biofilms: from the natural environment to infectious diseases. Nat. Rev. Microbiol. 2, 95–108 (2004).

21. Flemming, H.-C. et al. Biofilms: an emergent form of bacterial life. Nat. Rev. Microbiol. 14, 563–575 (2016).

22. Oña, L. et al. Obligate cross-feeding expands the metabolic niche of bacteria. Nat. Ecol. & Evol. 5, 1224–1232 (2021).

23. Irving, S. E., Choudhury, N. R. & Corrigan, R. M. The stringent response and physiological roles of (pp)pGpp in bacteria. Nat. Rev. Microbiol. 19, 256–271 (2021).

24. Boutte, C. C. & Crosson, S. Bacterial lifestyle shapes stringent response activation. Trends Microbiol. 21, 174–180 (2013).

25. Traxler, M. F. et al. The global, ppGpp-mediated stringent response to amino acid starvation in *Escherichia coli*. Mol. Microbiol. 68, 1128–1148 (2008).

26. Zhu, M. & Dai, X. Stringent response ensures the timely adaptation of bacterial growth to nutrient downshift. Nat. Commun. 14, 467 (2023).

27. Berdychowska, J., Boniecka, J. & Dąbrowska, G. B. The stringent response and its involvement in the reactions of bacterial cells to stress. Adv. Microbiol. 58, 127–142 (2019).

28. Zhang, Y.-M. & Rock, C. O. Membrane lipid homeostasis in bacteria. Nat. Rev. Microbiol. 6, 222–233 (2008).

29. Pérez Morales, T. G., Ho, T. D., Liu, W.-T., Dorrestein, P. C. & Ellermeier, C. D. Production of the cannibalism toxin SDP is a multistep process that requires SdpA and SdpB. J. Bacteriol. 195, 3244–3251 (2013).

30. Lamsa, A., Liu, W. T., Dorrestein, P. C. & Pogliano, K. The *Bacillus subtilis* cannibalism toxin SDP collapses the proton motive force and induces autolysis. Mol. Microbiol. 84, 486–500 (2012).

31. Redeker, C. & Briscoe, W. H. Interactions between mutant bacterial lipopolysaccharide (LPS-Ra) surface layers: surface vesicles, membrane fusion, and effect of Ca^2+^ and temperature. Langmuir 35, 15739–15750 (2019).

32. Zengler, K. & Zaramela, L. S. The social network of microorganisms - how auxotrophies shape complex communities. Nat. Rev. Microbiol. 16, 383–390 (2018).

33. Tilman, D., Kilham, S. S. & Kilham, P. Phytoplankton community ecology: the role of limiting nutrients. Annu. Rev. Ecol. Syst. 13, 349–372 (1982).

34. Ackermann, M. A functional perspective on phenotypic heterogeneity in microorganisms. Nat. Rev. Microbiol. 13, 497–508 (2015).

35. Dal Co, A., van Vliet, S., Kiviet, D. J., Schlegel, S. & Ackermann, M. Short-range interactions govern the dynamics and functions of microbial communities. *Nat*. Ecol. Evol. 4, 366–375 (2020).

36. Hartmann, R. et al. Quantitative image analysis of microbial communities with BiofilmQ. Nat. Microbiol. 6, 151–156 (2021).

37. Mhade, S. & Kaushik, K. S. Tools of the trade: image analysis programs for confocal laser-scanning microscopy studies of biofilms and considerations for their use by experimental researchers. ACS Omega 8, 20163–20177 (2023).

38. Cai, Y.-M. Non-surface attached bacterial aggregates: a ubiquitous third lifestyle. Front. Microbiol. 11, 557035 (2020).

39. Schäfer, H. et al. The alarmones (p)ppGpp are part of the heat shock response of *Bacillus subtilis*. PLoS Genet. 16, e1008275 (2020).

40. Milewska, K., Krause, K. & Szalewska-Pałasz, A. The stringent response of marine bacteria - assessment of (p)ppGpp accumulation upon stress conditions. J. Appl. Genet. 61, 123–130 (2020).

41. Coulthurst, S. The Type VI secretion system: a versatile bacterial weapon. Microbiology 165, 503–515 (2019).

42. Nikaido, H. Molecular basis of bacterial outer membrane permeability revisited. Microbiol. Mol. Biol. Rev. 67, 593–656 (2003).

43. Clifton, L. A. et al. Effect of divalent cation removal on the structure of gram-negative bacterial outer membrane models. Langmuir 31, 404–412 (2015).

44. Stempler, O. et al. Interspecies nutrient extraction and toxin delivery between bacteria. Nat. Commun. 8, 315 (2017).

45. Scarinci, G. et al. Enhanced metabolic entanglement emerges during the evolution of an interkingdom microbial community. Nat. Commun. 15, 7238 (2024).

46. Nadell, C. D., Drescher, K. & Foster, K. R. Spatial structure, cooperation and competition in biofilms. Nat. Rev. Microbiol. 14, 589–600 (2016).

47. Bäcker, M. et al. Spatial structure: shaping the ecology and evolution of microbial communities. FEMS Microbiol. Rev. 50, fuaf067 (2026).

48. Giri, S., Yousif, G., Shitut, S., Oña, L. & Kost, C. Prevalent emergence of reciprocity among cross-feeding bacteria. ISME Commun. 2, 71 (2022).

49. Preussger, D., Giri, S., Muhsal, L. K., Oña, L. & Kost, C. Reciprocal fitness feedbacks promote the evolution of mutualistic cooperation. Curr. Biol. 30, 3580–3590 (2020).

50. Bäckhed, F., Ley, R. E., Sonnenburg, J. L., Peterson, D. A. & Gordon, J. I. Host-bacterial mutualism in the human intestine. Science 307, 1915–1920 (2005).

51. Kim, D., Zeng, M. Y. & Núñez, G. The interplay between host immune cells and gut microbiota in chronic inflammatory diseases. Exp. Mol. Med. 49, e339–e339 (2017).

52. Pandey, K. & Saharan, B. S. Soil microbiomes: a promising strategy for boosting crop yield and advancing sustainable agriculture. Discov. Agric. 3, 54 (2025).

53. Tamang, K. R. et al. Soil microbiome for climate smart agriculture in legumes: a review. Curr. Microbiol. 83, 236 (2026).

54. Moretti, L. G. et al. Diverse bacterial consortia: key drivers of rhizosoil fertility modulating microbiome functions, plant physiology, nutrition, and soybean grain yield. *Environ*. Microbiome 19, 50 (2024).

55. Van Gestel, J., Weissing, F. J., Kuipers, O. P. & Kovács, A. T. Density of founder cells affects spatial pattern formation and cooperation in *Bacillus subtilis* biofilms. ISME J. 8, 2069–2079 (2014).

56. Schlechter, R. O. et al. Chromatic bacteria - a broad host-range plasmid and chromosomal insertion toolbox for fluorescent protein expression in bacteria. Front. Microbiol. 9, 3052 (2018).

57. Vanstockem, M., Michiels, K., Vanderleyden, J. & Van Gool, A. P. Transposon mutagenesis of *Azospirillum brasilense* and *Azospirillum lipoferum*: physical analysis of Tn5 and Tn5-Mob insertion mutants. Appl. Environ. Microbiol. 53, 410–415 (1987).

58. Tapuhi, Y., Schmidt, D. E., Lindner, W. & Karger, B. L. Dansylation of amino acids for high-performance liquid chromatography analysis. Anal. Biochem. 115, 123–129 (1981).

59. Takeuchi, T. 1.2.5. - HPLC of amino acids as dansyl and dabsyl derivatives. J. Chromatogr. Lib. 70, 229–241 (2005).

60. Giri, S. et al. Metabolic dissimilarity determines the establishment of cross-feeding interactions in bacteria. Curr. Biol. 31, 5547–5557 e5546 (2021).

61. Ihara, Y., Ohta, H. & Masuda, S. A highly sensitive quantification method for the accumulation of alarmone ppGpp in *Arabidopsis thaliana* using UPLC-ESI-qMS/MS. J. Plant Res. 128, 511–518 (2015).

62. RCoreTeam. (2023). R: a language and environment for statistical computing. R Foundation for Statistical Computing. Vienna, Austria. Retrieved from https://www.R-project.org/

