## Supplementary information for "Metabolic auxotrophies induce aggregation to facilitate nutrient acquisition from neighbouring cells"

---

[1] Division of Ecology, Department of Biology/Chemistry, Osnabrück University, Barbarastraße 13, 49076 Osnabrück, Germany.

[2] Center for Cellular Nanoanalytics, Department of Biology/Chemistry, Osnabrück University, Barbarastraße 11, 49076, Osnabrück, Germany

[3] Division of Biophysics, Department of Biology/Chemistry, Osnabrück University, Barbarastraße 11, 49076, Osnabrück, Germany

[4] Integrated Bioimaging Facility iBiOs, Department of Biology/Chemistry, Osnabrück University, Barbarastraße 11, 49076, Osnabrück, Germany

[5] Division of Functional Ecology, Department of Biology, Lund University, 22362 Lund, Sweden

[6] Institute of Biology-Microbiology, Freie Universität Berlin, Königin-Luise Straße 12-16, 14195, Berlin, Germany

[7] Division of Microbiology, Department of Biology/Chemistry, Osnabrück University, Barbarastraße 11, 49076 Osnabrück, Germany

[8] Institute of Biology, Leiden University, 2333 BE Leiden, Netherlands

[✉] **Corresponding authors:** C. Kost (christiankost@gmail.com) and B. Pauli (BenediktPauli@gmx.de)

---

### Table of contents



Supplementary Figures ... 3

Supplementary Tables ... 8

Supplementary Methods ... 26

Supplementary References ... 29

### Supplementary Figures

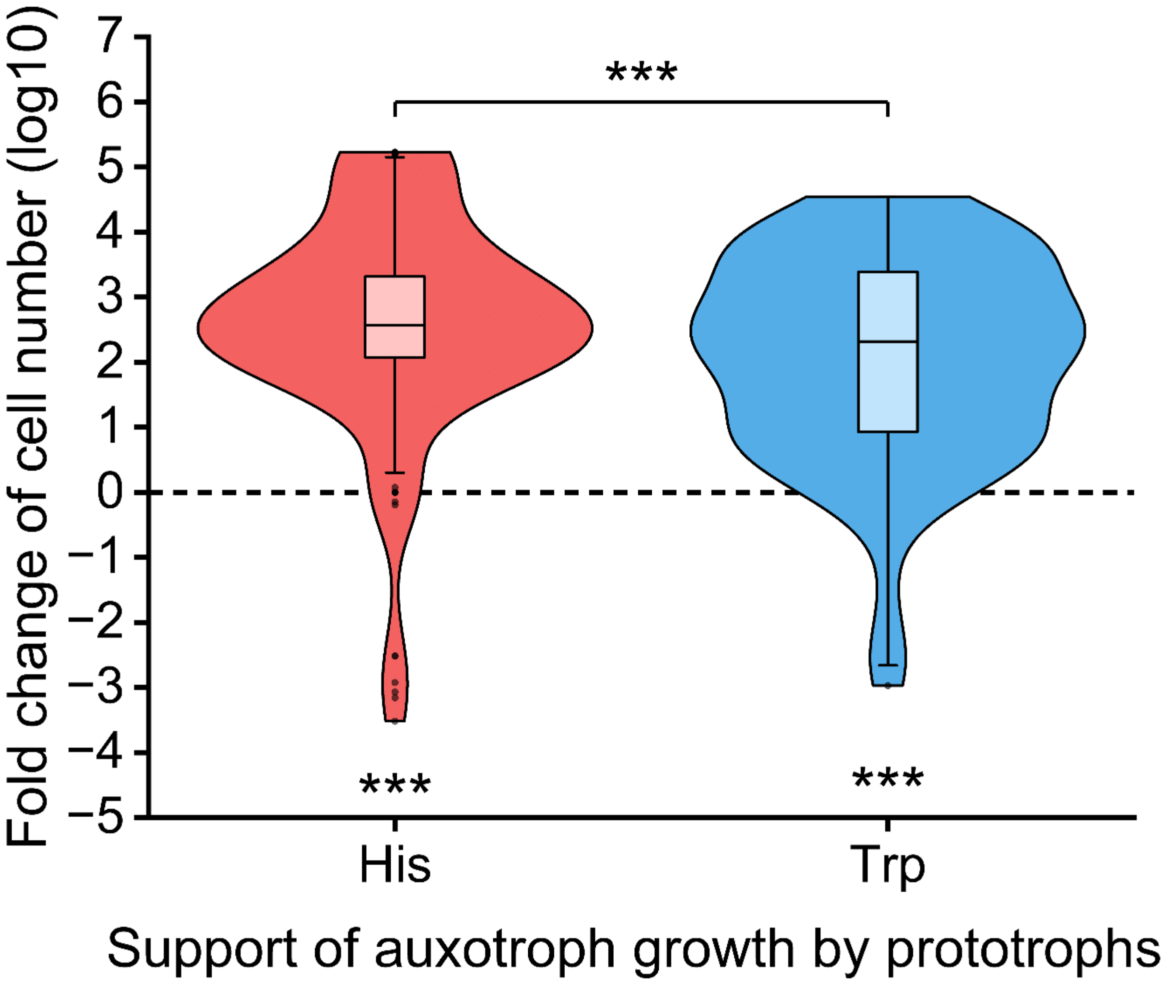


**Supplementary Figure 1. Growth support of auxotrophs by cocultured prototrophs depends on the kind of metabolic auxotrophy.** Box-violin plots show the cumulative fold-change in cell number of all strains auxotrophic for histidine (His, red) and tryptophan (Trp, blue) in pairwise coculture with the five prototrophic strains (see Supplementary Table 1) relative to their fold-change in cell number under unsupplemented monoculture conditions. The dashed zero-line indicates no difference between mono- and cocultures. Box plots display the median (horizontal line), interquartile range (IQR; boxes, 25-75 percentile), and 1.5x IQR whiskers. Violins visualise the data distribution based on kernel density estimation using the Silverman bandwidth without extension, scaled to the maximum of each individual distribution. Significant growth advantages resulting from coculturing auxotrophs with prototrophic strains are indicated by asterisks below violins (one-sample Wilcoxon Signed-Rank test against zero: His: $P < 1.0 \times 10^{-16}$; Trp: $P < 1.0 \times 10^{-16}$; $n = 160$). Asterisks above box-violin plots indicate significant differences between groups (linear mixed-effects model, F-test: $P = 8.323 \times 10^{-5}$, $F = 15.899$, $n = 160$). Statistical significance levels are ***$P < 0.001$. Source data are provided as a Source Data file.

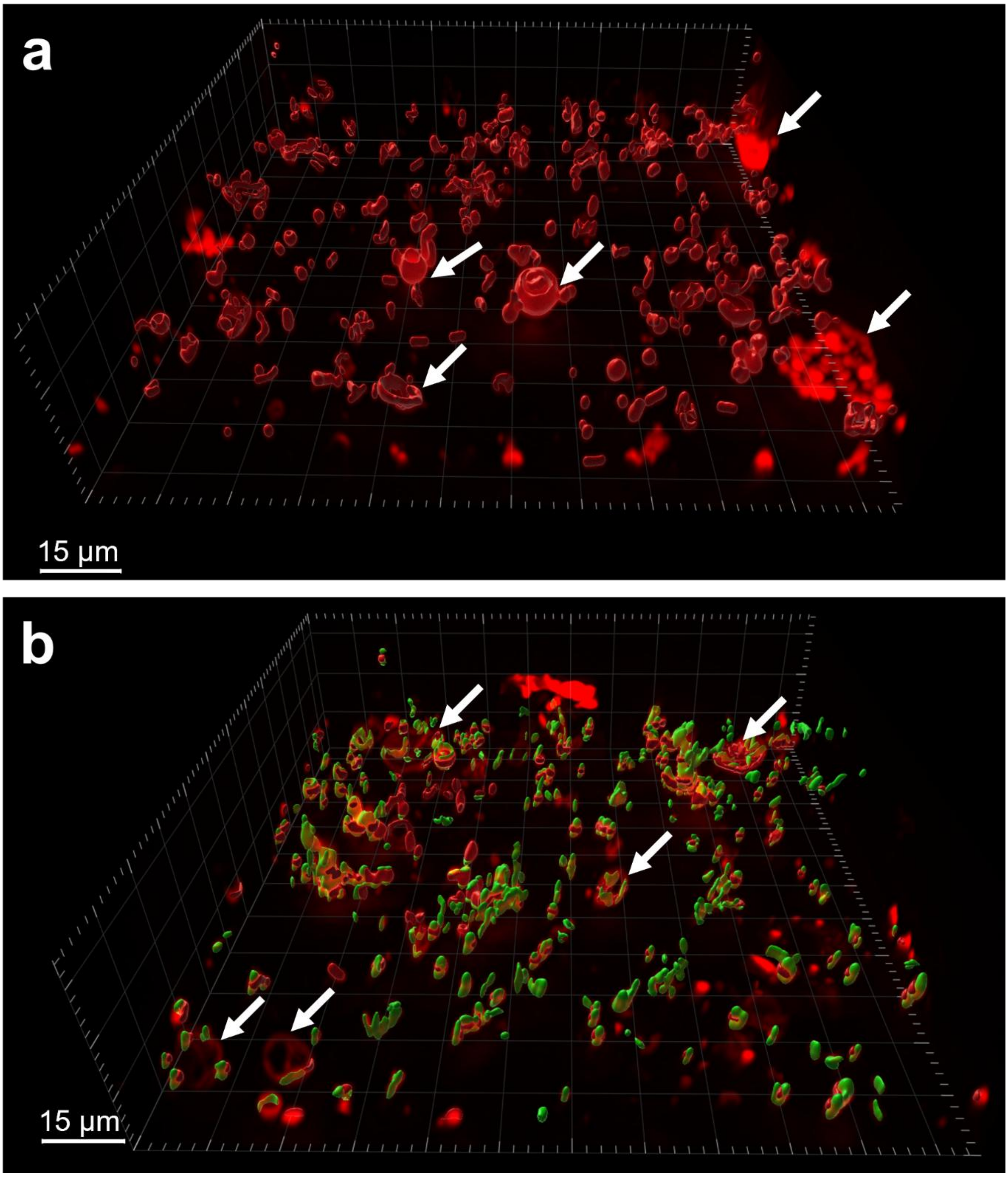


**Supplementary Figure 2. Prototrophic and auxotrophic cells lyse in the presence of *Bacillus subtilis* auxotrophs.** Shown are two representative 3D images of an unsupplemented **a** monoculture of *Bacillus subtilis* auxotrophic for tryptophan (red) and **b** coculture of *Bacillus subtilis* auxotrophic for histidine (red) and prototrophic cells of *Shewanella oneidensis* (green). The three-dimensional representation aids in identifying lysing cells and the corresponding cell debris (white arrows).

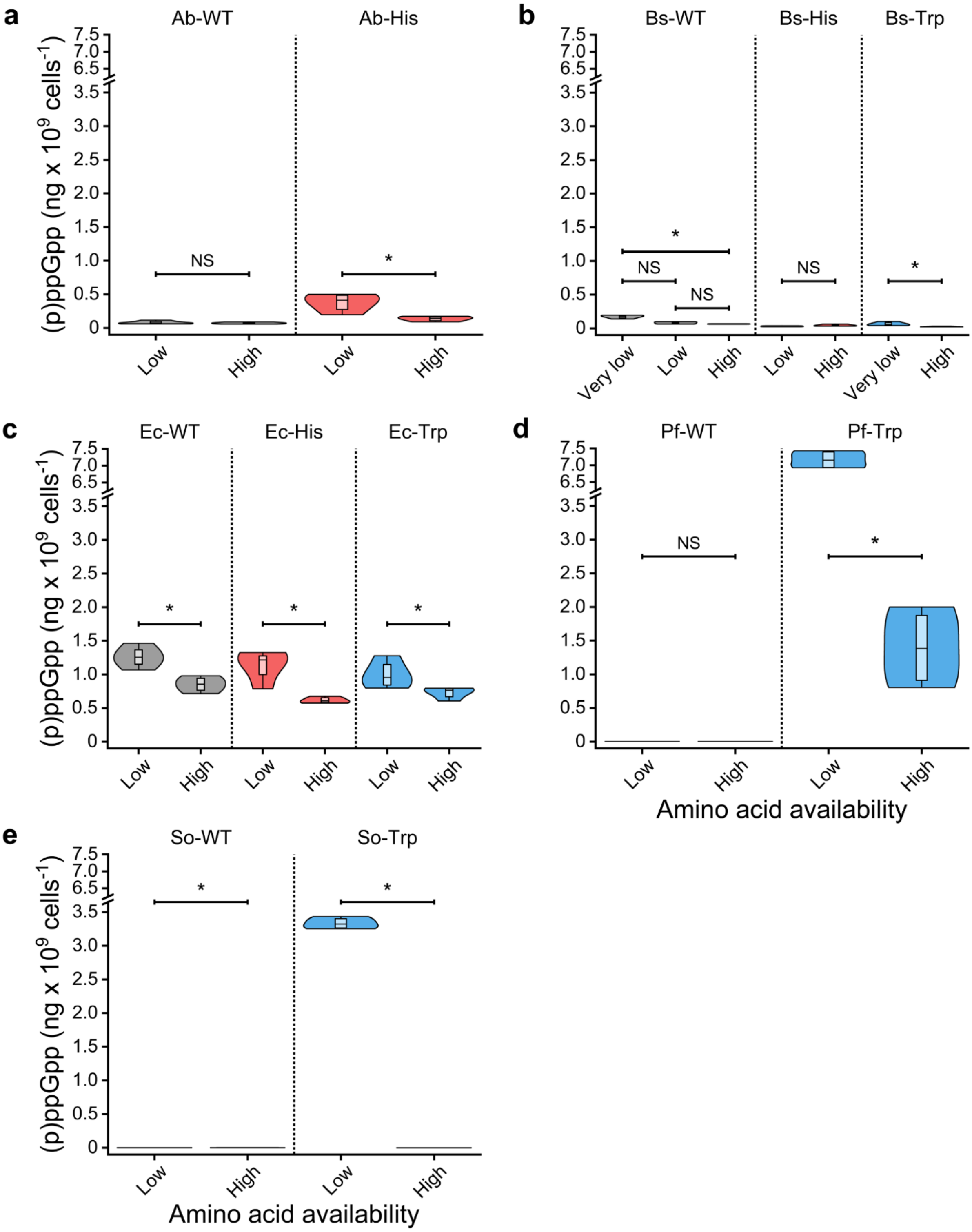



**Supplementary Figure 3. Amino acid availability alters (p)ppGpp concentrations in bacterial cells.** Shown are the (p)ppGpp concentrations of all individual prototrophic (grey violins), histidine-auxotrophic (red violins), and tryptophan-auxotrophic strains (blue violins) under monoculture conditions (see Supplementary Table 1 for abbreviations). Cultures were either supplemented with low (2-100 µM of both histidine and tryptophan) or high amounts of amino acids (150 µM of both histidine and tryptophan), depending on the specific requirements of each auxotrophic strain. In particular, the two *Bacillus subtilis* auxotrophic backgrounds required two distinct low-supplementation levels, which we refer to as very low (2 µM, for Bs-Trp) and low (10 µM, for Bs-His). Populations were probed in their mid-exponential growth phase and (p)ppGpp concentrations were determined by LC-MS/MS analysis. For a description of box-violin plots see Supplementary Fig. 1. Significantly different (p)ppGpp concentrations between groups are indicated by asterisks above the compared groups (two-sided Mann-Whitney U tests: $^{NS}P > 0.05$; $*P < 0.05$; $n = 4$). For multiple comparisons of *B. subtilis* prototrophs, a Kruskal-Wallis test followed by Benjamini-Hochberg correction was applied ($^{NS}P > 0.05$; $*P < 0.05$; $n = 4$). Exact P-values are reported in Supplementary Table 7. Source data are provided as a Source Data file.

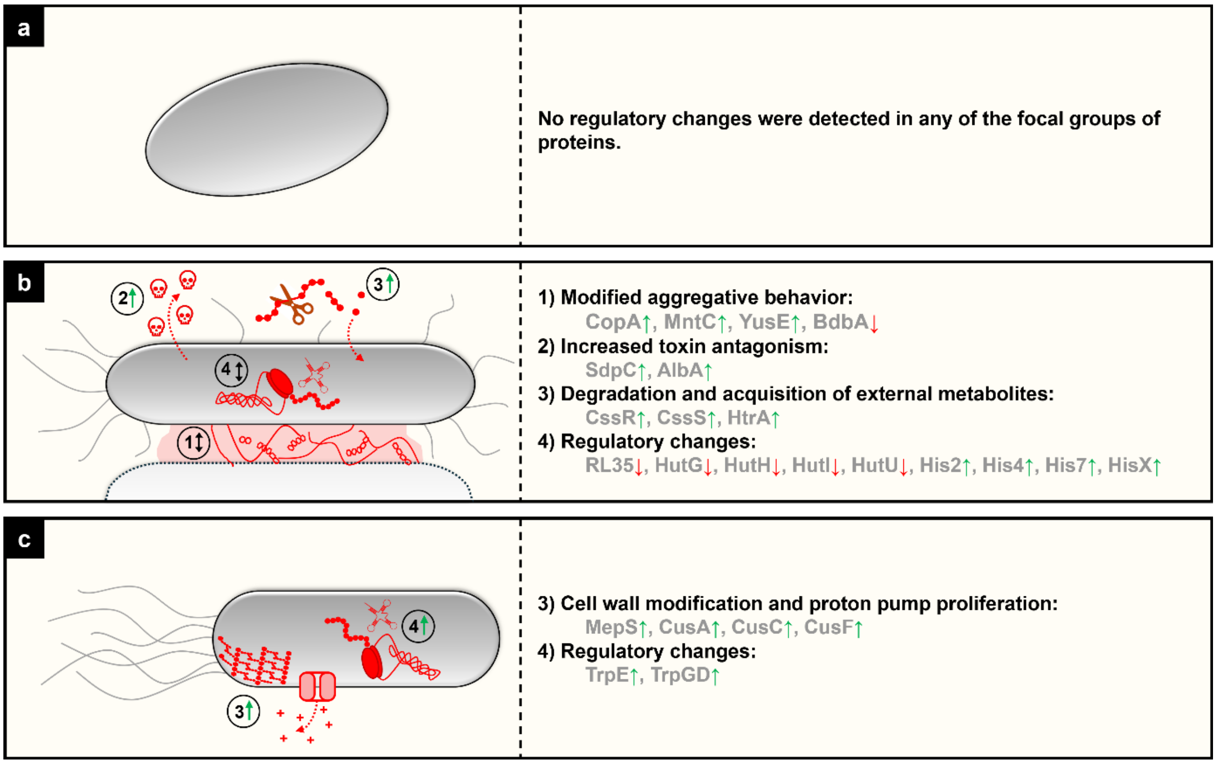


**Supplementary Figure 4. Withdrawal of external amino acid supply drives proteomic reconfigurations in prototrophs reflecting metabolic adaptation.** The proteomes of prototrophs (grey cells) of **a** *Acinetobacter baylyi*, **b** *Bacillus subtilis*, and **c** *Escherichia coli* were analysed by comparing the profiles of monocultures that were exposed to low (2-10 µM) and high (150 µM) levels of amino acid supplementation (i.e. both histidine and tryptophan). Statistically significant and biologically meaningful proteomic alterations were identified and grouped by function. Identified patterns are summarized graphically (left, numbered red pictographs) and listed in detail (right) with arrows indicating the direction of change. Source data of the individual strains are provided as Source Data files.

### Supplementary Tables

**Supplementary Table 1. Strains and their abbreviations used in this study.** $Kan^R$ indicates an antibiotic resistance for kanamycin. All strains were obtained from lab stocks and sources indicate original publications.

| Strain | Abbreviation | Source |
| --- | --- | --- |
| *Acinetobacter baylyi* ADP1 | Ab-WT | D'Souza et al., 2014; Vaneechoutte et al., 2006[1,2] |
| *Acinetobacter baylyi* ADP1 Δ*hisD* $Kan^R$ | Ab-His | Ona et al., 2021[3] |
| *Bacillus subtilis* DK1042 (NCIB 3610 $comI^{Q12L}$) | Bs-WT | Konkol et al., 2013[4] |
| *Bacillus subtilis* DK1042 (NCIB 3610 $comI^{Q12L}$) Δ*hisD* | Bs-His | Ona et al., 2021[3] |
| *Bacillus subtilis* DK1042 (NCIB 3610 $comI^{Q12L}$) Δ*trpC* | Bs-Trp | Ona et al., 2021[3] |
| *Escherichia coli* BW25113 | Ec-WT | Baba et al., 2006[5] |
| *Escherichia coli* BW25113 Δ*hisD* | Ec-His | Ona et al., 2021[3] |
| *Escherichia coli* BW25113 Δ*trpB* | Ec-Trp | Ona et al., 2021[3] |
| *Pseudomonas fluorescens* SBW25 | Pf-WT | Thompson et al., 1995[6] |
| *Pseudomonas fluorescens* SBW25 Δ*trpB* | Pf-Trp | Ona et al., 2021[3] |
| *Shewanella oneidensis* MR1 | So-WT | Ona et al., 2021[3] |
| *Shewanella oneidensis* MR1 Δ*hisD* | So-His | Ona et al., 2021[3] |
| *Shewanella oneidensis* MR1 Δ*trpB* | So-Trp | Ona et al., 2021[3] |

**Supplementary Table 2. Statistical results of comparisons with zero as shown in Figure 1.** Experimental groups consist of histidine (His-Auxo) and tryptophan auxotrophic strains (Trp-Auxo) from all five species (*A. baylyi* (Ab)*, B. subtilis* (Bs)*, E. coli* (Ec)*, P. fluorescens* (Pf)*,* and *S. oneidensis* (So)). Culturing conditions include unsupplemented (0 µM, -AA) monocultures (MONO) and pairwise cocultures with each of the five corresponding wild-type strains (CO). Panel ***a*** displays the pooled growth results of auxotrophs in coculture with individual wild type strains (WT) against the corresponding unsupplemented monocultured auxotrophs. Panel ***b*** shows the pooled growth results of individual auxotrophs in coculture with each wild type strain against the corresponding unsupplemented monoculture of each individual auxotrophic strain. P-values were determined by one-sample Wilcoxon Signed-Rank tests against zero with Benjamini-Hochberg correction (P), where zero represents the normalized fold change of unsupplemented monoculture condition. The sign and magnitude of the standardized test statistic (z) indicate the direction and effect size of the deviation from zero and n denotes the sample size per group. P values below the 16-decimal-place numeric precision limit of IBM SPSS Statistics are reported as $P < 1.0 \times 10^{-16}$.

| Figure | Group 1 | Group 2 | P | z | n |
| --- | --- | --- | --- | --- | --- |
| 1a | All His-Auxo (Ab-WT, -AA) | All His-Auxo (MONO, -AA) | $3.64 \times 10^{-5}$ | 4.286 | 32 |
| 1a | All His-Auxo (Bs-WT, -AA) | All His-Auxo (MONO, -AA) | $3.64 \times 10^{-5}$ | 4.286 | 32 |
| 1a | All His-Auxo (Ec-WT, -AA) | All His-Auxo (MONO, -AA) | 0.530 | 0.629 | 32 |
| 1a | All His-Auxo (Pf-WT, -AA) | All His-Auxo (MONO, -AA) | $3.64 \times 10^{-5}$ | 4.286 | 32 |
| 1a | All His-Auxo (So-WT, -AA) | All His-Auxo (MONO, -AA) | $1.58 \times 10^{-4}$ | 3.823 | 32 |
| 1a | All His-Auxo (MONO, +AA) | All His-Auxo (MONO, -AA) | $8.94 \times 10^{-5}$ | 4.015 | 32 |
| 1a | All Trp-Auxo (Ab-WT, -AA) | All Trp-Auxo (MONO, -AA) | $1.19 \times 10^{-6}$ | 4.937 | 32 |
| 1a | All Trp-Auxo (Bs-WT, -AA) | All Trp-Auxo (MONO, -AA) | $1.19 \times 10^{-6}$ | 4.937 | 32 |
| 1a | All Trp-Auxo (Ec-WT, -AA) | All Trp-Auxo (MONO, -AA) | $3.75 \times 10^{-3}$ | 2.898 | 32 |
| 1a | All Trp-Auxo (Pf-WT, -AA) | All Trp-Auxo (MONO, -AA) | $1.19 \times 10^{-6}$ | 4.937 | 32 |
| 1a | All Trp-Auxo (So-WT, -AA) | All Trp-Auxo (MONO, -AA) | $6.73 \times 10^{-6}$ | 4.541 | 32 |
| 1a | All Trp-Auxo (MONO, +AA) | All Trp-Auxo (MONO, -AA) | $1.19 \times 10^{-6}$ | 4.937 | 32 |
| 1b | Ab-His (CO, -AA) | Ab-His (MONO, -AA) | $< 1.0 \times 10^{-16}$ | 5.511 | 40 |
| 1b | Bs-His (CO, -AA) | Bs-His (MONO, -AA) | $5.42 \times 10^{-4}$ | 3.495 | 40 |
| 1b | Ec-His (CO, -AA) | Ec-His (MONO, -AA) | $< 1.0 \times 10^{-16}$ | 5.511 | 40 |
| 1b | So-His (CO, -AA) | So-His (MONO, -AA) | $1.00 \times 10^{-6}$ | 5.078 | 40 |
| 1b | Bs-Trp (CO, -AA) | Bs-Trp (MONO, -AA) | $9.44 \times 10^{-4}$ | 3.307 | 40 |
| 1b | Ec-Trp (CO, -AA) | Ec-Trp (MONO, -AA) | $< 1.0 \times 10^{-16}$ | 5.444 | 40 |
| 1b | Pf-Trp (CO, -AA) | Pf-Trp (MONO, -AA) | $< 1.0 \times 10^{-16}$ | 5.511 | 40 |
| 1b | So-Trp (CO, -AA) | SO-Trp (MONO, -AA) | $< 1.0 \times 10^{-16}$ | 5.160 | 40 |

**Supplementary Table 3. Statistical results of the between-group analysis shown in Figure 1.** Experimental groups consist of histidine (His-Auxo) and tryptophan auxotrophic strains (Trp-Auxo) from all five species (*A. baylyi* (Ab)*, B. subtilis* (Bs)*, E. coli* (Ec)*, P. fluorescens* (Pf)*, S. oneidensis* (So)). Culturing conditions include unsupplemented (0 µM, -AA) monocultures (MONO) and pairwise cocultures with each of the five corresponding wild-type strains (CO). Panel ***a*** displays the pooled growth results of auxotrophs in coculture with individual wild type strains (WT) against the corresponding unsupplemented monocultured auxotrophs. Panel ***b*** shows the pooled growth results of individual auxotrophs in coculture with each wild type strain relative to the corresponding unsupplemented monoculture of each individual auxotrophic strain. For between-groups analyses, P-values were determined by Kruskal-Wallis tests which have been corrected using the Benjamini-Hochberg procedure (P). The sign and magnitude of the standardized test statistic (z) indicate the direction and effect size of differences between groups and *n* denotes the sample size per group. P values below the 16-decimal-place numeric precision limit of IBM SPSS Statistics are reported as $P < 1.0 \times 10^{-16}$.

| Figure | Group 1 | Group 2 | P | z | n |
| --- | --- | --- | --- | --- | --- |
| 1a | All His-Auxo (Ab-WT, -AA) | All His-Auxo (Bs-WT, -AA) | 0.239 | -1.485 | 32 |
| 1a | All His-Auxo (Ab-WT, -AA) | All His-Auxo (Ec-WT, -AA) | 0.083 | 2.038 | 32 |
| 1a | All His-Auxo (Ab-WT, -AA) | All His-Auxo (Pf-WT, -AA) | 0.031 | -2.531 | 32 |
| 1a | All His-Auxo (Ab-WT, -AA) | All His-Auxo (So-WT, -AA) | 0.964 | -0.045 | 32 |
| 1a | All His-Auxo (Ab-WT, -AA) | All His-Auxo (MONO, +AA) | 0.083 | -2.04 | 32 |
| 1a | All His-Auxo (Ab-WT, -AA) | All Trp-Auxo (Ab-WT, -AA) | 0.316 | 1.279 | 32 |
| 1a | All His-Auxo (Ab-WT, -AA) | All Trp-Auxo (Bs-WT, -AA) | 0.058 | -2.234 | 32 |
| 1a | All His-Auxo (Ab-WT, -AA) | All Trp-Auxo (Ec-WT, -AA) | 0.578 | 0.717 | 32 |
| 1a | All His-Auxo (Ab-WT, -AA) | All Trp-Auxo (Pf-WT, -AA) | $2.54 \times 10^{-5}$ | -4.851 | 32 |
| 1a | All His-Auxo (Ab-WT, -AA) | All Trp-Auxo (So-WT, -AA) | 0.413 | 1.064 | 32 |
| 1a | All His-Auxo (Ab-WT, -AA) | All Trp-Auxo (MONO, +AA) | $7.27 \times 10^{-5}$ | -4.506 | 32 |
| 1a | All His-Auxo (Bs-WT, -AA) | All His-Auxo (Ec-WT, -AA) | $2.01 \times 10^{-3}$ | 3.523 | 32 |
| 1a | All His-Auxo (Bs-WT, -AA) | All His-Auxo (Pf-WT, -AA) | 0.415 | -1.046 | 32 |
| 1a | All His-Auxo (Bs-WT, -AA) | All His-Auxo (So-WT, -AA) | 0.247 | 1.44 | 32 |
| 1a | All His-Auxo (Bs-WT, -AA) | All His-Auxo (MONO, +AA) | 0.670 | -0.555 | 32 |
| 1a | All His-Auxo (Bs-WT, -AA) | All Trp-Auxo (Ab-WT, -AA) | 0.859 | 0.207 | 32 |
| 1a | All His-Auxo (Bs-WT, -AA) | All Trp-Auxo (Bs-WT, -AA) | 0.565 | -0.749 | 32 |
| 1a | All His-Auxo (Bs-WT, -AA) | All Trp-Auxo (Ec-WT, -AA) | 0.565 | 0.768 | 32 |
| 1a | All His-Auxo (Bs-WT, -AA) | All Trp-Auxo (Pf-WT, -AA) | $3.14 \times 10^{-3}$ | -3.366 | 32 |

| | | | | | |
|---|---|---|---|---|---|
| 1a | All His-Auxo (Bs-WT, -AA) | All Trp-Auxo (So-WT, -AA) | 0.753 | 0.421 | 32 |
| 1a | All His-Auxo (Bs-WT, -AA) | All Trp-Auxo (MONO, +AA) | $8.32 \times 10^{-3}$ | -3.021 | 32 |
| 1a | All His-Auxo (Bs-WT, -AA) | All His-Auxo (Pf-WT, -AA) | $6.47 \times 10^{-5}$ | -4.569 | 32 |
| 1a | All His-Auxo (Bs-WT, -AA) | All His-Auxo (So-WT, -AA) | 0.079 | -2.083 | 32 |
| 1a | All His-Auxo (Bs-WT, -AA) | All His-Auxo (MONO, +AA) | $3.00 \times 10^{-4}$ | -4.078 | 32 |
| 1a | All His-Auxo (Bs-WT, -AA) | All Trp-Auxo (Ab-WT, -AA) | $3.54 \times 10^{-3}$ | -3.316 | 32 |
| 1a | All His-Auxo (Bs-WT, -AA) | All Trp-Auxo (Bs-WT, -AA) | $1.60 \times 10^{-4}$ | -4.272 | 32 |
| 1a | All His-Auxo (Bs-WT, -AA) | All Trp-Auxo (Ec-WT, -AA) | 0.018 | -2.755 | 32 |
| 1a | All His-Auxo (Bs-WT, -AA) | All Trp-Auxo (Pf-WT, -AA) | $3.71 \times 10^{-10}$ | -6.889 | 32 |
| 1a | All His-Auxo (Bs-WT, -AA) | All Trp-Auxo (So-WT, -AA) | $6.69 \times 10^{-3}$ | -3.102 | 32 |
| 1a | All His-Auxo (Bs-WT, -AA) | All Trp-Auxo (MONO, +AA) | $1.98 \times 10^{-9}$ | -6.544 | 32 |
| 1a | All His-Auxo (Pf-WT, -AA) | All His-Auxo (So-WT, -AA) | 0.034 | 2.486 | 32 |
| 1a | All His-Auxo (Pf-WT, -AA) | All His-Auxo (MONO, +AA) | 0.710 | 0.491 | 32 |
| 1a | All His-Auxo (Pf-WT, -AA) | All Trp-Auxo (Ab-WT, -AA) | 0.323 | 1.253 | 32 |
| 1a | All His-Auxo (Pf-WT, -AA) | All Trp-Auxo (Bs-WT, -AA) | 0.816 | 0.297 | 32 |
| 1a | All His-Auxo (Pf-WT, -AA) | All Trp-Auxo (Ec-WT, -AA) | 0.128 | 1.814 | 32 |
| 1a | All His-Auxo (Pf-WT, -AA) | All Trp-Auxo (Pf-WT, -AA) | 0.050 | -2.32 | 32 |
| 1a | All His-Auxo (Pf-WT, -AA) | All Trp-Auxo (So-WT, -AA) | 0.241 | 1.468 | 32 |
| 1a | All His-Auxo (Pf-WT, -AA) | All Trp-Auxo (MONO, +AA) | 0.091 | -1.975 | 32 |
| 1a | All His-Auxo (So-WT, -AA) | All His-Auxo (MONO, +AA) | 0.089 | -1.995 | 32 |
| 1a | All His-Auxo (So-WT, -AA) | All Trp-Auxo (Ab-WT, -AA) | 0.326 | 1.233 | 32 |
| 1a | All His-Auxo (So-WT, -AA) | All Trp-Auxo (Bs-WT, -AA) | 0.063 | -2.189 | 32 |
| 1a | All His-Auxo (So-WT, -AA) | All Trp-Auxo (Ec-WT, -AA) | 0.602 | 0.672 | 32 |
| 1a | All His-Auxo (So-WT, -AA) | All Trp-Auxo (Pf-WT, -AA) | $2.54 \times 10^{-5}$ | -4.806 | 32 |
| 1a | All His-Auxo (So-WT, -AA) | All Trp-Auxo (So-WT, -AA) | 0.424 | 1.018 | 32 |
| 1a | All His-Auxo (So-WT, -AA) | All Trp-Auxo (MONO, +AA) | $7.70 \times 10^{-5}$ | -4.461 | 32 |
| 1a | All His-Auxo (MONO, +AA) | All Trp-Auxo (Ab-WT, -AA) | 0.565 | 0.762 | 32 |
| 1a | All His-Auxo (MONO, +AA) | All Trp-Auxo (Bs-WT, -AA) | 0.859 | 0.194 | 32 |
| 1a | All His-Auxo (MONO, +AA) | All Trp-Auxo (Ec-WT, -AA) | 0.299 | 1.323 | 32 |
| 1a | All His-Auxo (MONO, +AA) | All Trp-Auxo (Pf-WT, -AA) | 0.016 | -2.811 | 32 |
| 1a | All His-Auxo (MONO, +AA) | All Trp-Auxo (So-WT, -AA) | 0.443 | 0.977 | 32 |
| 1a | All His-Auxo (MONO, +AA) | All Trp-Auxo (MONO, +AA) | 0.035 | -2.466 | 32 |

| | | | | | |
|---|---|---|---|---|---|
| 1a | All Trp-Auxo (Ab-WT, -AA) | All Trp-Auxo (Bs-WT, -AA) | 0.448 | -0.956 | 32 |
| 1a | All Trp-Auxo (Ab-WT, -AA) | All Trp-Auxo (Ec-WT, -AA) | 0.670 | 0.561 | 32 |
| 1a | All Trp-Auxo (Ab-WT, -AA) | All Trp-Auxo (Pf-WT, -AA) | $1.79 \times 10^{-3}$ | -3.573 | 32 |
| 1a | All Trp-Auxo (Ab-WT, -AA) | All Trp-Auxo (So-WT, -AA) | 0.859 | -0.215 | 32 |
| 1a | All Trp-Auxo (Ab-WT, -AA) | All Trp-Auxo (MONO, +AA) | $4.58 \times 10^{-3}$ | -3.227 | 32 |
| 1a | All Trp-Auxo (Bs-WT, -AA) | All Trp-Auxo (Ec-WT, -AA) | 0.231 | 1.517 | 32 |
| 1a | All Trp-Auxo (Bs-WT, -AA) | All Trp-Auxo (Pf-WT, -AA) | 0.025 | -2.617 | 32 |
| 1a | All Trp-Auxo (Bs-WT, -AA) | All Trp-Auxo (So-WT, -AA) | 0.354 | 1.171 | 32 |
| 1a | All Trp-Auxo (Bs-WT, -AA) | All Trp-Auxo (MONO, +AA) | 0.054 | -2.272 | 32 |
| 1a | All Trp-Auxo (Ec-WT, -AA) | All Trp-Auxo (Pf-WT, -AA) | $2.61 \times 10^{-4}$ | -4.134 | 32 |
| 1a | All Trp-Auxo (Ec-WT, -AA) | All Trp-Auxo (So-WT, -AA) | 0.790 | -0.346 | 32 |
| 1a | All Trp-Auxo (Ec-WT, -AA) | All Trp-Auxo (MONO, +AA) | $8.37 \times 10^{-4}$ | -3.789 | 32 |
| 1a | All Trp-Auxo (Pf-WT, -AA) | All Trp-Auxo (So-WT, -AA) | $8.37 \times 10^{-4}$ | 3.788 | 32 |
| 1a | All Trp-Auxo (Pf-WT, -AA) | All Trp-Auxo (MONO, +AA) | 0.790 | 0.345 | 32 |
| 1a | All Trp-Auxo (So-WT, -AA) | All Trp-Auxo (MONO, +AA) | $2.54 \times 10^{-3}$ | -3.442 | 32 |
| 1b | Ab-His (CO, -AA) | Bs-His (CO, -AA) | $7.90 \times 10^{-10}$ | 6.294 | 40 |
| 1b | Ab-His (CO, -AA) | Ec-His (CO, -AA) | $1.24 \times 10^{-14}$ | 7.935 | 40 |
| 1b | Ab-His (CO, -AA) | So-His (CO, -AA) | $7.46 \times 10^{-14}$ | 7.680 | 40 |
| 1b | Ab-His (CO, -AA) | Bs-Trp (CO, -AA) | $< 1.0 \times 10^{-16}$ | 8.501 | 40 |
| 1b | Ab-His (CO, -AA) | Ec-Trp (CO, -AA) | $< 1.0 \times 10^{-16}$ | 10.592 | 40 |
| 1b | Ab-His (CO, -AA) | Pf-Trp (CO, -AA) | 0.415 | 0.982 | 40 |
| 1b | Ab-His (CO, -AA) | So-Trp (CO, -AA) | $1.55 \times 10^{-15}$ | 8.219 | 40 |
| 1b | Bs-His (CO, -AA) | Ec-His (CO, -AA) | 0.141 | 1.641 | 40 |
| 1b | Bs-His (CO, -AA) | So-His (CO, -AA) | 0.221 | 1.387 | 40 |
| 1b | Bs-His (CO, -AA) | Bs-Trp (CO, -AA) | 0.045 | 2.208 | 40 |
| 1b | Bs-His (CO, -AA) | Ec-Trp (CO, -AA) | $3.71 \times 10^{-5}$ | 4.298 | 40 |
| 1b | Bs-His (CO, -AA) | Pf-Trp (CO, -AA) | $2.54 \times 10^{-7}$ | -5.311 | 40 |
| 1b | Bs-His (CO, -AA) | So-Trp (CO, -AA) | 0.080 | 1.926 | 40 |
| 1b | Ec-His (CO, -AA) | So-His (CO, -AA) | 0.799 | -0.254 | 40 |
| 1b | Ec-His (CO, -AA) | Bs-Trp (CO, -AA) | 0.661 | 0.567 | 40 |
| 1b | Ec-His (CO, -AA) | Ec-Trp (CO, -AA) | 0.015 | 2.657 | 40 |
| 1b | Ec-His (CO, -AA) | Pf-Trp (CO, -AA) | $1.12 \times 10^{-11}$ | -6.952 | 40 |

| | | | | | |
|---|---|---|---|---|---|
| 1b | Ec-His (CO, -AA) | So-Trp (CO, -AA) | 0.799 | 0.285 | 40 |
| 1b | So-His (CO, -AA) | Bs-Trp (CO, -AA) | 0.501 | 0.821 | 40 |
| 1b | So-His (CO, -AA) | Ec-Trp (CO, -AA) | $7.19 \times 10^{-3}$ | 2.912 | 40 |
| 1b | So-His (CO, -AA) | Pf-Trp (CO, -AA) | $5.93 \times 10^{-11}$ | -6.698 | 40 |
| 1b | So-His (CO, -AA) | So-Trp (CO, -AA) | 0.661 | 0.539 | 40 |
| 1b | Bs-Trp (CO, -AA) | Ec-Trp (CO, -AA) | 0.057 | 2.091 | 40 |
| 1b | Bs-Trp (CO, -AA) | Pf-Trp (CO, -AA) | $2.21 \times 10^{-13}$ | -7.519 | 40 |
| 1b | Bs-Trp (CO, -AA) | So-Trp (CO, -AA) | 0.799 | 0.282 | 40 |
| 1b | Ec-Trp (CO, -AA) | Pf-Trp (CO, -AA) | $< 1.0 \times 10^{-16}$ | -9.610 | 40 |
| 1b | Ec-Trp (CO, -AA) | So-Trp (CO, -AA) | 0.031 | -2.373 | 40 |
| 1b | Pf-Trp (CO, -AA) | So-Trp (CO, -AA) | $1.61 \times 10^{-12}$ | 7.237 | 40 |

**Supplementary Table 4. The amount of amino acids accumulating in monoculture supernatants of prototrophs cannot explain the growth of auxotrophs in cocultures.** Supernatants of monocultures were harvested in their mid-exponential growth phase and the concentration of amino acids was quantified by LC-MS/MS analysis. Prototrophic strains (WT) of all five species (i.e. *A. baylyi* (Ab), *B. subtilis* (Bs), *E. coli* (Ec), *P. fluorescens* (Pf), and *S. oneidensis* (So)) were analysed with 4-fold replication (n). Values above (>) or below (<) the amino acid-specific detection limits are indicated accordingly. The two focal amino acids histidine and tryptophane are highlighted in bold letters.

| Amino acid concentration [µM] | Ab-WT | Bs-WT | Ec-WT | Pf-WT | So-WT |
| --- | --- | --- | --- | --- | --- |
| Alanine | < 1.642 | 9.239 | < 1.642 | 9.979 | 3.994 |
| Arginine | < 0.840 | < 0.840 | < 0.840 | < 0.840 | < 0.840 |
| Asparagine | < 1.107 | < 1.107 | < 1.107 | < 1.107 | < 1.107 |
| Aspartic acid | < 3.297 | 3.757 | < 3.297 | 7.400 | < 3.297 |
| Cysteine | < 3.622 | < 3.622 | < 3.622 | < 3.622 | < 3.622 |
| Glutamic acid | 8.299 | > 26.847 | 3.556 | > 26.847 | 4.268 |
| Glutamine | < 0.334 | 1.193 | < 0.334 | < 0.334 | < 0.334 |
| Glycine | < 1.949 | 2.548 | < 1.949 | < 1.949 | < 1.949 |
| **Histidine** | **< 2.829** | **< 2.829** | **< 2.829** | **< 2.829** | **< 2.829** |
| Isoleucine | < 0.372 | < 0.372 | < 0.372 | < 0.372 | < 0.372 |
| Leucine | < 0.372 | < 0.372 | < 0.372 | < 0.372 | < 0.372 |
| Lysine | < 1.001 | < 1.001 | < 1.001 | < 1.001 | < 1.001 |
| Methionine | < 0.327 | < 0.327 | < 0.327 | < 0.327 | < 0.327 |
| Phenylalanine | 0.482 | < 0.295 | < 0.295 | < 0.295 | < 0.295 |
| Proline | < 0.424 | 0.837 | < 0.424 | < 0.424 | > 34.309 |
| Serine | < 1.392 | < 1.392 | < 1.392 | < 1.392 | < 1.392 |
| Threonine | < 1.228 | < 1.228 | < 1.228 | < 1.228 | < 1.228 |
| **Tryptophan** | **< 0.080** | **< 0.080** | **< 0.080** | **< 0.080** | **< 0.080** |
| Tyrosine | 0.396 | < 0.269 | < 0.269 | < 0.269 | 0.514 |
| Valine | 0.731 | 1.415 | < 0.416 | 1.810 | 1.524 |

**Supplementary Table 5. Individual statistical analysis of strain-specific aggregative behaviour as shown in condensed form in Figure 2.** Experimental groups consist of histidine and tryptophan auxotrophic *B. subtilis* and *E. coli* strains, together with the corresponding prototrophic wild type strains from all five experimental species (see Supplementary Table 1 for abbreviations). Culturing conditions include unsupplemented (0 µM, -AA) and amino acid supplemented (150 µM histidine and tryptophan each, +AA) monocultures, alongside pairwise cocultures of auxotrophs with each of the corresponding wild type strains. Compared are the clustering likelihoods of each strain under unsupplemented conditions relative to amino acid supplemented conditions. Each comparison focuses on a single strain and clustering type (Focus), either self-clustering (Se) within homotypic cells or partner-clustering (Pa) between genetically different cells. P-values were determined by two-sided Mann-Whitney U tests (P). The sign and magnitude of the standardised test statistic (z) indicate the direction and effect size of the difference between conditions. In connection with the P-values they are used to derive the clustering propensity (Cp), which indicates a significantly decreased (-1), increased (+1), or not significantly different (0) degree of aggregation observed under unsupplemented conditions. n denotes the sample sizes of the compared groups separated by a slash.

| Figure | Group 1 | Group 2 | Focus | P | z | Cp | n |
| --- | --- | --- | --- | --- | --- | --- | --- |
| 2 | Ab-WT (-AA) | Ab-WT (+AA) | WT-Se | $6.04 \times 10^{-6}$ | - 4.528 | - 1 | 60/60 |
| 2 | Bs-WT (-AA) | Bs-WT (+AA) | WT-Se | $8.44 \times 10^{-18}$ | 8.596 | 1 | 60/60 |
| 2 | Ec-WT (-AA) | Ec-WT (+AA) | WT-Se | 0.594 | - 0.535 | 0 | 60/60 |
| 2 | Pf-WT (-AA) | Pf-WT (+AA) | WT-Se | $6.74 \times 10^{-6}$ | - 4.504 | - 1 | 60/60 |
| 2 | So-WT (-AA) | So-WT (+AA) | WT-Se | 0.011 | 2.554 | 1 | 60/60 |
| 2 | Bs-His (-AA) | Bs-His (+AA) | Auxo-Se | $2.51 \times 10^{-7}$ | 5.247 | 1 | 60/60 |
| 2 | Ec-His (-AA) | Ec-His (+AA) | Auxo -Se | $8.14 \times 10^{-6}$ | 4.464 | 1 | 60/60 |
| 2 | Bs-Trp (-AA) | Bs-Trp (+AA) | Auxo -Se | NA | NA | NA | 0/60 |
| 2 | Ec-Trp (-AA) | Ec-Trp (+AA) | Auxo -Se | 0.024 | 2.257 | 1 | 59/60 |
| 2 | Ab-WT + Bs-His (-AA) | Ab-WT + Bs-His (+AA) | Auxo -Se | $8.79 \times 10^{-21}$ | - 9.352 | - 1 | 60/60 |
| 2 | Ab-WT + Bs-His (-AA) | Ab-WT + Bs-His (+AA) | Auxo -Pa | 0.240 | - 1.178 | 0 | 60/60 |
| 2 | Ab-WT + Bs-His (-AA) | Ab-WT + Bs-His (+AA) | WT-Se | $2.39 \times 10^{-20}$ | - 9.246 | - 1 | 60/60 |
| 2 | Ab-WT + Bs-His (-AA) | Ab-WT + Bs-His (+AA) | WT-Pa | 0.032 | - 2.146 | - 1 | 60/60 |
| 2 | Bs-WT + Bs-His (-AA) | Bs-WT + Bs-His (+AA) | Auxo -Se | $2.03 \times 10^{-14}$ | - 7.652 | - 1 | 44/60 |
| 2 | Bs-WT + Bs-His (-AA) | Bs-WT + Bs-His (+AA) | Auxo -Pa | 0.002 | 3.028 | 1 | 44/60 |
| 2 | Bs-WT + Bs-His (-AA) | Bs-WT + Bs-His (+AA) | WT-Se | $3.70 \times 10^{-4}$ | 3.563 | 1 | 60/60 |
| 2 | Bs-WT + Bs-His (-AA) | Bs-WT + Bs-His (+AA) | WT-Pa | $4.69 \times 10^{-5}$ | 4.073 | 1 | 60/60 |
| 2 | Ec-WT + Bs-His (-AA) | Ec-WT + Bs-His (+AA) | Auxo -Se | $5.35 \times 10^{-10}$ | - 6.215 | - 1 | 18/60 |

| | | | | | | | |
|---|---|---|---|---|---|---|---|
| 2 | Ec-WT + Bs-His (-AA) | Ec-WT + Bs-His (+AA) | Auxo -Pa | 0.433 | 0.790 | 0 | 18/60 |
| 2 | Ec-WT + Bs-His (-AA) | Ec-WT + Bs-His (+AA) | WT-Se | 0.005 | - 2.841 | - 1 | 60/59 |
| 2 | Ec-WT + Bs-His (-AA) | Ec-WT + Bs-His (+AA) | WT-Pa | 0.052 | 1.944 | 0 | 60/59 |
| 2 | Pf-WT + Bs-His (-AA) | Pf-WT + Bs-His (+AA) | Auxo -Se | 0.023 | - 2.277 | - 1 | 14/60 |
| 2 | Pf-WT + Bs-His (-AA) | Pf-WT + Bs-His (+AA) | Auxo -Pa | $5.47 \times 10^{-8}$ | - 5.442 | - 1 | 14/60 |
| 2 | Pf-WT + Bs-His (-AA) | Pf-WT + Bs-His (+AA) | WT-Se | $7.31 \times 10^{-12}$ | - 6.854 | - 1 | 59/60 |
| 2 | Pf-WT + Bs-His (-AA) | Pf-WT + Bs-His (+AA) | WT-Pa | $1.05 \times 10^{-5}$ | - 4.409 | - 1 | 59/60 |
| 2 | So-WT + Bs-His (-AA) | So-WT + Bs-His (+AA) | Auxo -Se | NA | NA | NA | 0/59 |
| 2 | So-WT + Bs-His (-AA) | So-WT + Bs-His (+AA) | Auxo -Pa | NA | NA | NA | 0/59 |
| 2 | So-WT + Bs-His (-AA) | So-WT + Bs-His (+AA) | WT-Se | NA | NA | NA | 0/59 |
| 2 | So-WT + Bs-His (-AA) | So-WT + Bs-His (+AA) | WT-Pa | NA | NA | NA | 0/59 |
| 2 | Ab-WT + Bs-Trp (-AA) | Ab-WT + Bs-Trp (+AA) | Auxo -Se | $2.02 \times 10^{-15}$ | - 7.943 | - 1 | 60/60 |
| 2 | Ab-WT + Bs-Trp (-AA) | Ab-WT + Bs-Trp (+AA) | Auxo -Pa | $3.08 \times 10^{-9}$ | 5.930 | 1 | 60/60 |
| 2 | Ab-WT + Bs-Trp (-AA) | Ab-WT + Bs-Trp (+AA) | WT-Se | $2.13 \times 10^{-14}$ | - 7.645 | - 1 | 60/60 |
| 2 | Ab-WT + Bs-Trp (-AA) | Ab-WT + Bs-Trp (+AA) | WT-Pa | $2.11 \times 10^{-4}$ | 3.708 | 1 | 60/60 |
| 2 | Bs-WT + Bs-Trp (-AA) | Bs-WT + Bs-Trp (+AA) | Auxo -Se | 0.028 | 2.195 | 1 | 57/60 |
| 2 | Bs-WT + Bs-Trp (-AA) | Bs-WT + Bs-Trp (+AA) | Auxo -Pa | $7.39 \times 10^{-10}$ | - 6.160 | - 1 | 57/60 |
| 2 | Bs-WT + Bs-Trp (-AA) | Bs-WT + Bs-Trp (+AA) | WT-Se | 0.011 | 2.534 | 1 | 60/60 |
| 2 | Bs-WT + Bs-Trp (-AA) | Bs-WT + Bs-Trp (+AA) | WT-Pa | $2.84 \times 10^{-10}$ | - 6.310 | - 1 | 60/60 |
| 2 | Ec-WT + Bs-Trp (-AA) | Ec-WT + Bs-Trp (+AA) | Auxo -Se | 0.691 | - 0.401 | 0 | 42/60 |
| 2 | Ec-WT + Bs-Trp (-AA) | Ec-WT + Bs-Trp (+AA) | Auxo -Pa | 0.397 | 0.850 | 0 | 42/60 |
| 2 | Ec-WT + Bs-Trp (-AA) | Ec-WT + Bs-Trp (+AA) | WT-Se | 0.358 | - 0.923 | 0 | 60/56 |
| 2 | Ec-WT + Bs-Trp (-AA) | Ec-WT + Bs-Trp (+AA) | WT-Pa | $1.71 \times 10^{-4}$ | - 3.761 | - 1 | 60/56 |
| 2 | Pf-WT + Bs-Trp (-AA) | Pf-WT + Bs-Trp (+AA) | Auxo -Se | 0.292 | - 1.057 | 0 | 48/60 |
| 2 | Pf-WT + Bs-Trp (-AA) | Pf-WT + Bs-Trp (+AA) | Auxo -Pa | $4.10 \times 10^{-4}$ | - 3.537 | - 1 | 48/60 |
| 2 | Pf-WT + Bs-Trp (-AA) | Pf-WT + Bs-Trp (+AA) | WT-Se | $9.92 \times 10^{-10}$ | - 6.113 | - 1 | 60/60 |
| 2 | Pf-WT + Bs-Trp (-AA) | Pf-WT + Bs-Trp (+AA) | WT-Pa | 0.757 | - 0.312 | 0 | 60/60 |
| 2 | So-WT + Bs-Trp (-AA) | So-WT + Bs-Trp (+AA) | Auxo -Se | 0.002 | - 3.152 | - 1 | 59/60 |
| 2 | So-WT + Bs-Trp (-AA) | So-WT + Bs-Trp (+AA) | Auxo -Pa | $4.83 \times 10^{-4}$ | 3.492 | 1 | 59/60 |
| 2 | So-WT + Bs-Trp (-AA) | So-WT + Bs-Trp (+AA) | WT-Se | $8.90 \times 10^{-16}$ | - 8.044 | - 1 | 60/60 |
| 2 | So-WT + Bs-Trp (-AA) | So-WT + Bs-Trp (+AA) | WT-Pa | $5.48 \times 10^{-10}$ | 6.207 | 1 | 60/60 |
| 2 | Ab-WT + Ec-His (-AA) | Ab-WT + Ec-His (+AA) | Auxo -Se | 0.244 | - 1.170 | 0 | 19/60 |

| | | | | | | | |
|---|---|---|---|---|---|---|---|
| 2 | Ab-WT + Ec-His (-AA) | Ab-WT + Ec-His (+AA) | Auxo -Pa | $1.35 \times 10^{-7}$ | - 5.278 | - 1 | 19/60 |
| 2 | Ab-WT + Ec-His (-AA) | Ab-WT + Ec-His (+AA) | WT-Se | 0.006 | 2.765 | 1 | 60/60 |
| 2 | Ab-WT + Ec-His (-AA) | Ab-WT + Ec-His (+AA) | WT-Pa | $8.20 \times 10^{-4}$ | - 3.349 | - 1 | 60/60 |
| 2 | Bs-WT + Ec-His (-AA) | Bs-WT + Ec-His (+AA) | Auxo -Se | 0.026 | - 2.228 | - 1 | 33/60 |
| 2 | Bs-WT + Ec-His (-AA) | Bs-WT + Ec-His (+AA) | Auxo -Pa | 0.023 | 2.286 | 1 | 33/60 |
| 2 | Bs-WT + Ec-His (-AA) | Bs-WT + Ec-His (+AA) | WT-Se | $1.40 \times 10^{-5}$ | - 4.347 | - 1 | 60/60 |
| 2 | Bs-WT + Ec-His (-AA) | Bs-WT + Ec-His (+AA) | WT-Pa | 0.150 | - 1.441 | 0 | 60/60 |
| 2 | Ec-WT + Ec-His (-AA) | Ec-WT + Ec-His (+AA) | Auxo -Se | 0.739 | 0.737 | 0 | 46/59 |
| 2 | Ec-WT + Ec-His (-AA) | Ec-WT + Ec-His (+AA) | Auxo -Pa | 0.003 | 2.925 | 1 | 46/59 |
| 2 | Ec-WT + Ec-His (-AA) | Ec-WT + Ec-His (+AA) | WT-Se | 0.228 | 1.209 | 0 | 60/59 |
| 2 | Ec-WT + Ec-His (-AA) | Ec-WT + Ec-His (+AA) | WT-Pa | $1.24 \times 10^{-7}$ | 5.290 | 1 | 60/59 |
| 2 | Pf-WT + Ec-His (-AA) | Pf-WT + Ec-His (+AA) | Auxo -Se | $7.02 \times 10^{-12}$ | 6.860 | 1 | 57/57 |
| 2 | Pf-WT + Ec-His (-AA) | Pf-WT + Ec-His (+AA) | Auxo -Pa | 0.340 | - 0.956 | 0 | 57/57 |
| 2 | Pf-WT + Ec-His (-AA) | Pf-WT + Ec-His (+AA) | WT-Se | $7.12 \times 10^{-16}$ | - 8.071 | - 1 | 60/60 |
| 2 | Pf-WT + Ec-His (-AA) | Pf-WT + Ec-His (+AA) | WT-Pa | $4.19 \times 10^{-7}$ | - 5.063 | - 1 | 60/60 |
| 2 | So-WT + Ec-His (-AA) | So-WT + Ec-His (+AA) | Auxo -Se | NA | NA | NA | 0/60 |
| 2 | So-WT + Ec-His (-AA) | So-WT + Ec-His (+AA) | Auxo -Pa | NA | NA | NA | 0/60 |
| 2 | So-WT + Ec-His (-AA) | So-WT + Ec-His (+AA) | WT-Se | NA | NA | NA | 0/60 |
| 2 | So-WT + Ec-His (-AA) | So-WT + Ec-His (+AA) | WT-Pa | NA | NA | NA | 0/60 |
| 2 | Ab-WT + Ec-Trp (-AA) | Ab-WT + Ec-Trp (+AA) | Auxo -Se | 0.002 | - 3.045 | - 1 | 34/60 |
| 2 | Ab-WT + Ec-Trp (-AA) | Ab-WT + Ec-Trp (+AA) | Auxo -Pa | 0.004 | - 2.872 | - 1 | 34/60 |
| 2 | Ab-WT + Ec-Trp (-AA) | Ab-WT + Ec-Trp (+AA) | WT-Se | $1.13 \times 10^{-6}$ | - 4.871 | - 1 | 60/60 |
| 2 | Ab-WT + Ec-Trp (-AA) | Ab-WT + Ec-Trp (+AA) | WT-Pa | 0.300 | 1.039 | 0 | 60/60 |
| 2 | Bs-WT + Ec-Trp (-AA) | Bs-WT + Ec-Trp (+AA) | Auxo -Se | 0.144 | 1.466 | 0 | 24/60 |
| 2 | Bs-WT + Ec-Trp (-AA) | Bs-WT + Ec-Trp (+AA) | Auxo -Pa | $2.16 \times 10^{-4}$ | 3.705 | 1 | 24/60 |
| 2 | Bs-WT + Ec-Trp (-AA) | Bs-WT + Ec-Trp (+AA) | WT-Se | $2.10 \times 10^{-5}$ | - 4.257 | - 1 | 55/59 |
| 2 | Bs-WT + Ec-Trp (-AA) | Bs-WT + Ec-Trp (+AA) | WT-Pa | 0.662 | - 0.440 | 0 | 55/59 |
| 2 | Ec-WT + Ec-Trp (-AA) | Ec-WT + Ec-Trp (+AA) | Auxo -Se | $9.73 \times 10^{-5}$ | 3.900 | 1 | 52/60 |
| 2 | Ec-WT + Ec-Trp (-AA) | Ec-WT + Ec-Trp (+AA) | Auxo -Pa | $1.99 \times 10^{-4}$ | 3.723 | 1 | 52/60 |
| 2 | Ec-WT + Ec-Trp (-AA) | Ec-WT + Ec-Trp (+AA) | WT-Se | 0.223 | 1.220 | 0 | 60/60 |
| 2 | Ec-WT + Ec-Trp (-AA) | Ec-WT + Ec-Trp (+AA) | WT-Pa | 0.016 | 2.414 | 1 | 60/60 |
| 2 | Pf-WT + Ec-Trp (-AA) | Pf-WT + Ec-Trp (+AA) | Auxo -Se | $6.29 \times 10^{-9}$ | 5.812 | 1 | 54/56 |

| | | | | | | | |
|---|---|---|---|---|---|---|---|
| 2 | Pf-WT + Ec-Trp (-AA) | Pf-WT + Ec-Trp (+AA) | Auxo -Pa | $3.93 \times 10^{-5}$ | 4.114 | 1 | 54/56 |
| 2 | Pf-WT + Ec-Trp (-AA) | Pf-WT + Ec-Trp (+AA) | WT-Se | $3.30 \times 10^{-15}$ | - 7.882 | - 1 | 60/60 |
| 2 | Pf-WT + Ec-Trp (-AA) | Pf-WT + Ec-Trp (+AA) | WT-Pa | $9.86 \times 10^{-6}$ | - 4.423 | - 1 | 60/60 |
| 2 | So-WT + Ec-Trp (-AA) | So-WT + Ec-Trp (+AA) | Auxo -Se | 0.042 | 2.035 | 1 | 49/60 |
| 2 | So-WT + Ec-Trp (-AA) | So-WT + Ec-Trp (+AA) | Auxo -Pa | $4.70 \times 10^{-6}$ | 4.581 | 1 | 49/60 |
| 2 | So-WT + Ec-Trp (-AA) | So-WT + Ec-Trp (+AA) | WT-Se | $2.33 \times 10^{-17}$ | - 8.479 | - 1 | 60/59 |
| 2 | So-WT + Ec-Trp (-AA) | So-WT + Ec-Trp (+AA) | WT-Pa | $6.47 \times 10^{-15}$ | 7.797 | 1 | 60/59 |

**Supplementary Table 6. Statistical results of the comparisons shown in Figure 3.** Experimental groups include the pooled results of all monocultured prototrophs (WT) and auxotrophs (Auxo) (Fig. 3). Compared are all pairwise combinations of lowly supplemented (2-100 µM histidine and tryptophan each, Low AA) and fully supplemented (150 µM histidine and tryptophan each, +AA) groups. P-values were determined by Kruskal-Wallis tests which have been corrected using the Benjamini-Hochberg procedure (P). The sign and magnitude of the standardized test statistic (z) indicate the direction and effect size of differences between groups. n denotes the sample sizes of the compared groups separated by a slash. P values below the 16-decimal-place numeric precision limit of IBM SPSS Statistics are reported as $P < 1.0 \times 10^{-16}$.

| Figure | Group 1 | Group 2 | P | z | n |
| --- | --- | --- | --- | --- | --- |
| 3 | All WT (Low AA) | All WT (+ AA) | 0.635 | 0.474 | 20/20 |
| 3 | All WT (Low AA) | All Auxo (Low AA) | $2,11 \times 10^{-3}$ | - 3.388 | 20/32 |
| 3 | All WT (Low AA) | All Auxo (+ AA) | 0.635 | - 0.611 | 20/28 |
| 3 | All WT (+ AA) | All Auxo (Low AA) | $5,44 \times 10^{-4}$ | - 3.914 | 20/32 |
| 3 | All WT (+ AA) | All Auxo (+ AA) | 0.392 | -1.124 | 20/28 |
| 3 | All Auxo (Low AA) | All Auxo (+ AA) | 0.005 | 3.040 | 32/28 |

**Supplementary Table 7. Statistical results of comparisons shown in Supplementary Figure 3.** Experimental groups encompass all monocultured prototrophs and auxotrophs used (see Supplementary Table 1 for abbreviations). (p)ppGpp concentrations of each strain quantified in low (2-100 µM histidine and tryptophan each) and high (150 µM histidine and tryptophan each, +AA) levels of amino acid supplementation were compared. P-values were determined by two-sided Mann-Whitney U tests (P) and for backgrounds with more than two groups a Kruskal-Wallis test with Benjamini-Hochberg correction was applied (P*). The sign and magnitude of the standardized test statistic (z) indicate the direction and effect size of differences between groups and n denotes the sample size per group. P values below the 16-decimal-place numeric precision limit of IBM SPSS Statistics are reported as $P < 1.0 \times 10^{-16}$.

| Figure | Group 1 | Group 2 | P (P*) | z | n |
|---|---|---|---|---|---|
| S3a | Ab-WT (10 µM AA) | Ab-WT (+ AA) | 0.886 | 0.289 | 4 |
| S3a | Ab-His (10 µM AA) | Ab-His (+ AA) | 0.029 | 2.309 | 4 |
| S3b | Bs-WT (2 µM AA) | Bs-WT (10 µM AA) | 0.094 * | 1.863 * | 4 |
| S3b | Bs-WT (2 µM AA) | Bs-WT (+ AA) | 0.013 * | 2.844 * | 4 |
| S3b | Bs-WT (10 µM AA) | Bs-WT (+ AA) | 0.327 * | 0.981 * | 4 |
| S3b | Bs-His (10 µM AA) | Bs-His (+ AA) | 0.200 | - 1.443 | 4 |
| S3b | Bs-Trp (2 µM AA) | Bs-Trp (+ AA) | 0.029 | 2.309 | 4 |
| S3c | Ec-WT (10 µM AA) | Ec-WT (+ AA) | 0.029 | 2.309 | 4 |
| S3c | Ec-His (10 µM AA) | Ec-His (+ AA) | 0.029 | 2.309 | 4 |
| S3c | Ec-Trp (10 µM AA) | Ec-Trp (+ AA) | 0.029 | 2.309 | 4 |
| S3d | Pf-WT (100 µM AA) | Pf-WT (+ AA) | 0.343 | - 1.155 | 4 |
| S3d | Pf-His (100 µM AA) | Pf-His (+ AA) | 0.016 | 2.460 | 4 |
| S3e | So-WT (30 µM AA) | So-WT (+ AA) | 0.029 | - 2.309 | 4 |
| S3e | So-Trp (30 µM AA) | So-Trp (+ AA) | 0.029 | 2.309 | 4 |

**Supplementary Table 8. Plasmids used for fluorescence labelling.** The plasmids encode fluorescent proteins for green (GFP, sGFP2) and red fluorescence (mKate2, mCardinal), as well as cassettes conferring resistance to the antibiotics chloramphenicol ($Chlor^R$), ampicillin ($Amp^R$), and/or gentamicin ($Gent^R$).

| Plasmid name | Relevant features | Source |
| --- | --- | --- |
| *phyGFP* | GFP fluorescence, $Amp^R$, $Chlor^R$ | Van Gestel et al., 2014[7] |
| *phymKATE2* | mKate2 fluorescence, $Amp^R$, $Chlor^R$ | Van Gestel et al., 2014[7] |
| *pMRE-Tn7-132* | sGFP2 fluorescence, $Amp^R$, $Chlor^R$ | Schlechter et al., 2018[8] |
| *pMRE-Tn7-136* | mCardinal fluorescence, $Amp^R$, $Chlor^R$ | Schlechter et al., 2018[8] |
| *pMRE-Tn7-142* | sGFP2 fluorescence, $Amp^R$, $Chlor^R$, $Gent^R$ | Schlechter et al., 2018[8] |
| *pMRE-Tn7-146* | sGFP2 fluorescence, $Amp^R$, $Chlor^R$, $Gent^R$ | Schlechter et al., 2018[8] |

**Supplementary Table 9. Culture volumes used to prepare microscopy samples based on the optical density ($OD_{600nm}$) of the focal culture.**

| **$OD_{600nm}$** | < 0.05 | 0.05-0.10 | 0.10-0.15 | 0.15-0.20 | > 0.2 |
| --- | --- | --- | --- | --- | --- |
| **Volume used** | 1:25 | 1:30 | 1:35 | 1:40 | 1:45 |

**Supplementary Table 10. Culture volumes used to extract (p)ppGpp from cultures based on their optical density ($OD_{600nm}$).**

| **$OD_{600nm}$** | < 0.02 | 0.02-0.05 | 0.05-0.1 | 0.1-0.15 | 0.15-0.2 | > 0.2 |
| --- | --- | --- | --- | --- | --- | --- |
| **Volume used (ml)** | 24 | 16 | 10 | 8 | 6 | 5 |

**Supplementary Table 11. Elution gradient used for LC-MS/MS based (p)ppGpp analysis.** The gradient specifies the ratio of mobile phase A to mobile phase B, including the duration of the linear increase, maintenance, and linear decrease of the corresponding ratios.

| Time point (min) | Mobile phase A (%) | Mobile phase B (%) |
| --- | --- | --- |
| 0.0 | 80 | 20 |
| 2.0 | 60 | 40 |
| 4.0 | 0 | 100 |
| 6.0 | 0 | 100 |
| 6.1 | 80 | 20 |
| 8.0 | 80 | 20 |

**Supplementary Table 12. Composition of 10-fold competence medium (CM) stock solution.** All components for the 10-fold CM are dissolved in 40-50 ml of sterile ultrapure water, subsequently adjusted to a final volume of 100 ml, filter-sterilised, and stored in the dark at -20 °C. Components were purchased from Carl Roth GmbH.

| Components per 100 ml $H_2O$ | Quantities |
| --- | --- |
| $K_2HPO_4 \cdot 3\ H_2O$ | 14.036 g |
| $KH_2PO_4$ | 5.239 g |
| Glucose | 20 g |
| Tri-Na Citrate | 0.8823 g |
| Ferric $NH_4$ citrate | 0.022 g |
| Casein hydrolysate | 1 g |
| K glutamate | 2 g |

### Supplementary Methods

#### Supplementary Method 1.

##### DNA transformation of *Bacillus subtilis* using chemical enhanced natural competence

Strains were first streaked from -80 °C storage onto lysogeny broth (LB) agar plates and incubated overnight at 37 °C. The following day, 3 ml of LB medium was inoculated with individually picked colonies and incubated overnight at 37 °C with shaking at 200 rpm. On the third day, complete CM (Competence Medium) was prepared by mixing 1.8 ml sterile ultrapure water with 200 µl of a 10-fold competence medium stock (Supplementary Table 12), adding 6.7 µl of magnesium sulphate (1 M) and, if required, 150 µM of corresponding amino acids. Then, 50 µl of an overnight culture were added to 2 ml of this complete CM. The resulting culture was grown at 37 °C for three to five hours or longer depending on the culture density. Subsequently, 400 µl of the culture were mixed with DNA (usually 1 µg) in a 1.5 ml tube and grown for an additional two hours at 37°C. Cultures were then plated on selective antibiotic plates and incubated at 37 °C. Since competence is repressed in the presence of detergents, all solutions were prepared in flasks that had been washed ten times with distilled water before use.

#### Supplementary Method 2.

##### DNA transformation of *Escherichia coli* using electro-competence

Strains were first streaked from -80 °C cultures onto lysogeny broth (LB) agar plates, with antibiotic selection where necessary, and grown overnight at 30 °C. The following day, 3 ml of LB medium was inoculated with individually picked colonies and incubated overnight at 30 °C with shaking at 200 rpm. On the third day, the preculture was added to 40 ml of fresh LB medium at a ratio of 1:100 and incubated at 30 °C to an $OD_{600nm}$ of approximately 0.6 (0.5-0.8). The culture was then pre-chilled on ice for 15 min. Cells were subsequently centrifuged for 15 min at 6,000 × g and the pellet was resuspended in 10 ml of ice-cold 10% (v/v) glycerol. This step was repeated twice and the final pellet was resuspended in 1 ml of ice-cold 10% (v/v) glycerol. For electroporation, 200 µl of this ice-cold cell suspension was mixed with 100 ng of DNA. Immediately after electroporation, 800 µl of LB was added and aliquots of the transformed cells were plated on selective LB agar plates.

### Supplementary Method 3.

#### Determination of time to mid exponential growth

The time each strain and coculture required to reach its mid-exponential growth phase ($T_{mid}$) was determined for starved (i.e. genotype-specific concentrations between 0 and 100 µM of both histidine and tryptophan supplementation) and non-starved conditions (i.e. 150 µM of both histidine and tryptophan supplementation). This timepoint is critical, as it marks a stage at which nutritional stress and the corresponding demand for amino acids should be high in auxotrophs, while strains are generally expected to continuously release amino acids during growth. In addition, sampling cells at this stage ensures a sufficiently large population size and avoids confounding effects arising once cells enter the stationary phase.

To identify $T_{mid}$ for each culture, growth kinetic experiments were conducted. For this, four to eight precultures were used to inoculate monocultures with no (0 µM), low (10 µM of both histidine and tryptophan), or high (150 µM of both histidine and tryptophan) levels of amino acid supplementation. However, in some instances, the low supplementation regime had to be adjusted to maintain growth in some auxotrophic strains (Supplementary Table 1), namely Bs-Trp (2 µM of both histidine and tryptophan), Pf-Trp (100 µM of both histidine and tryptophan), So-His (40 µM of both histidine and tryptophan), and So-Trp (30 µM of both histidine and tryptophan). Cocultures were inoculated into MMAB either with (150 µM both histidine and tryptophan) or without amino acid supplementation (0 µM), since auxotrophic growth should either be fully dependent or independent of amino acids provided by prototrophic wild types.

50 µl of the resulting test cultures were transferred to a 384-well microplate (Greiner Bio-One) and placed into a FilterMax F5 microplate reader operated with SoftMax Pro 7 software (Molecular Devices). The program was set to a 48-hour cycle to measure the $OD_{600nm}$ every 30 minutes, while alternating between non-shaken and orbital shaken condition every 5 minutes, and maintaining a consistent growth temperature of 30 °C. The obtained growth parameters were analysed using the *Growthcurver* package[9] in *R 4.3.0*[10]. *Growthcurver* fits logistic growth curves to the experimental data and determines the parameter $T_{mid}$ via the following formula:

$$N_t = \frac{K}{1 + (\frac{K - N_0}{N_0})e^{-rt}}$$

$T_{mid}$ represents the time ($t$), at which the population size $N_t$ is equal to half the carrying capacity ($K$). Correspondingly, the population size at the beginning of the growth curve is given by $N_0$, and the unrestricted, intrinsic growth rate of the population is denoted by $r$. Medians of the obtained $T_{mid}$ values were set as extraction timepoints for the corresponding experiments described in the main text.

### Supplementary References


1. D'Souza, G. *et al.* Less is more: selective advantages can explain the prevalent loss of biosynthetic genes in bacteria. *Evolution* **68**, 2559-2570 (2014).
2. Vaneechoutte, M. *et al.* Naturally transformable *Acinetobacter* sp. strain ADP1 belongs to the newly described species *Acinetobacter baylyi*. *Appl. Environ. Microbiol.* **72**, 932-936 (2006).
3. Oña, L. *et al.* Obligate cross-feeding expands the metabolic niche of bacteria. *Nat. Ecol. Evol.* **5**, 1224-1232 (2021).
4. Konkol, M. A., Blair, K. M. & Kearns, D. B. Plasmid-encoded ComI inhibits competence in the ancestral 3610 strain of *Bacillus subtilis*. *J. Bacteriol* **195**, 4085-4093 (2013).
5. Baba, T. *et al.* Construction of *Escherichia coli* K-12 in-frame, single-gene knockout mutants: the Keio collection. *Mol. Syst. Biol.* **2**, 2006.0008 (2006).
6. Thompson, I. P., Lilley, A. K., Ellis, R. J., Bramwell, P. A. & Bailey, M. J. Survival, colonization and dispersal of genetically modified *Pseudomonas fluorescens* SBW25 in the phytosphere of field grown sugar beet. *Nat. Biotechnol.* **13**, 1493-1497 (1995).
7. Van Gestel, J., Weissing, F. J., Kuipers, O. P. & Kovács, A. T. Density of founder cells affects spatial pattern formation and cooperation in *Bacillus subtilis* biofilms. *ISME J.* **8**, 2069-2079 (2014).
8. Schlechter, R. O. *et al.* Chromatic bacteria - a broad host-range plasmid and chromosomal insertion toolbox for fluorescent protein expression in bacteria. *Front. Microbiol.* **9**, 3052 (2018).
9. Sprouffske, K. & Wagner, A. Growthcurver: an R package for obtaining interpretable metrics from microbial growth curves. *BMC Bioinform.* **17**, 172 (2016).
10. RCoreTeam. (2023). R: a language and environment for statistical computing. *R Foundation for Statistical Computing. Vienna, Austria.* Retrieved from https://www.R-project.org/
